# Evasive mimicry and altitude shape the community structure of diverse neotropical limenitidine butterflies

**DOI:** 10.64898/2026.12.11.773219

**Authors:** Erika Páez V, Maël Doré, Nathalia Artieda, María Fernanda Checa, Gael J. Kergoat, Anderson Medina, Sebastian Mena, Sofia Nogales, Patricio Salazar-Carrión, Karina Torres, Keith Willmott, Marianne Elias

## Abstract

Incorporating phylogenetics into community ecology research has improved our understanding of the processes that shape species assemblages and composition. Habitat filtering and competitive interactions are key processes that structure communities, but positive interactions, such as mimicry based on chemical defence, can also influence community structure. Previous work has shown that such mimicry promotes species co-occurrence and that multiple ecological dimensions co-evolve with mimicry, due to positive frequency-dependent selection on the warning signal. Here we study the role of an alternative form of mimicry, termed evasive mimicry, where predator learning is mediated by prey escape ability rather than unpalatability. In this study, we examined how communities of Neotropical limenitidine butterflies (*Adelpha* and *Adelphina*) are structured in relation to evasive mimicry and altitude. Our results reveal an overall pattern of phylogenetic overdispersion (closely related species co-occurring less often than expected under random species distribution) that seems to mask a finer structure across the altitudinal gradient. As in chemically-defended mimicry systems we found that co-mimetic species co-occurred more often than expected at random, and shared their altitudinal niche more often than predicted from the phylogeny. Yet, the patterns found here were not as pervasive as those described in chemically-defended systems. We attribute these differences to environmental, notably thermal, constraints for strong flight in evasive prey, coupled with relaxed selection from predation, since learning in evasive prey systems is fast and rarely lethal. Overall, these findings highlight the need for further research into the mechanisms underlying evasive mimicry and provide a basis for a better understanding of the evolutionary processes shaping these communities.

## INTRODUCTION

Many biological communities are phylogenetically structured, exhibiting non-random patterns of evolutionary relatedness among constituent species (Webb et al., 2002). One of the major questions in ecology is to understand the mechanisms determining the species composition and structure of these communities. Species distributions and the assembly of communities arise from a combination of both stochastic (neutral) processes, such as drift and random dispersal, and deterministic processes, such as selection driven by abiotic and biotic factors (Laughlin & Abella, 2007; Webb, 2000; Wisz et al., 2013). Such deterministic processes are mediated by traits. Because trait differences between species often correlate with time since divergence, phylogenies can serve as a proxy for species ecological similarity (Webb, 2000), allowing examination of the processes driving community structure. Altitudinal gradients are particularly useful for studying the role of abiotic factors in community assembly (e.g., Andean hummingbird communities (Graham et al., 2009), since climatic conditions are strongly correlated with altitude (Fougeray et al., 2026). In the case of biotic factors, competition is often seen as the major force shaping community assemblages, whereas the role of positive interactions (e.g., facilitation, mutualism, or commensalism) in the evolution of communities is less often studied (but see Chazot et al., 2014; Filotas et al., 2010; Valdovinos, 2019; Valiente-Banuet & Verdú, 2007). Nevertheless, positive interactions may provide an important mechanism for generating species-rich communities by allowing co-existence of species that otherwise compete for resources (Aubier et al., 2017; Gross, 2008).

Müllerian mimicry among defended prey species is a type of positive interaction that can shape local species assemblages and affect species distribution over large spatial scales (Alexandrou et al., 2011; Basu et al., 2023; Chazot et al., 2014; Doré et al., 2023; Pérochon et al., 2025; Willmott et al., 2017). Classical Müllerian mimicry theory posits that naive predators must attack several unpalatable and/or toxic prey individuals before learning to avoid their colour pattern.

When multiple prey share the same colour pattern, mortality incurred during predator learning is shared across co-mimetic species, benefiting all co-mimics (Müller, 1879). Sets of similar-looking species are known as mimicry rings (Mallet & Gilbert, 2008). In chemically-defended butterflies, co-mimetic species co-occur more often than expected at random (Chazot et al., 2014; Doré et al., 2023; Pérochon et al., 2025). Moreover, mimicry drives convergence among species along multiple ecological axes. Such axes can correspond to microhabitats and host plants (Aubier & Elias, 2020; Beccaloni, 1997; Elias et al., 2008; Willmott et al., 2017; Willmott & Mallet, 2004), altitudinal niche (Chazot et al., 2014), and climatic niche (Doré et al., 2023; Pérochon et al., 2025), increasing co-occurrence among co-mimics and, consequently, reducing mortality from predation.

Evasive mimicry (Lindroth, 1971; Someren & Jackson, 1959) is another kind of mutualistic interaction and one that has been largely overlooked until recently (Pinheiro & Freitas, 2014; Pinheiro et al., 2016; Loeffler-Henry & Sherratt, 2024). Similar to classical mimicry (associated with chemical defences), predator selection on hard-to-catch prey might favour convergence in colour patterns that advertise escaping ability (Linke et al., 2022; Páez et al., 2021). Yet, there may also be some differences, perhaps stemming from the effectiveness of the defence in the different systems. For example, in a laboratory study Páez et al. (2021) found that birds showed faster learning and broader generalisation of evasive butterfly prey compared to chemically defended prey. Whether evasive mimicry also promotes co-occurrence of species harbouring similar colour patterns and coevolution of multiple dimensions of the ecological niche with mimicry is still unknown.

The diverse Neotropical limenitidine butterflies, consisting of the genera *Adelpha* Hübner and *Adelphina* Páez & Willmott (*ca.* 90 species in total), range from sea level to over 3000 m (Willmott, 2003a, 2003b), with marked latitudinal and altitudinal gradients in species richness that peak at the base of the eastern Andes and in the western Amazon basin. The group also shows altitudinal segregation into distinct lowland and montane species, with partially independent distribution patterns on opposite Andean slopes (i.e., East and West) in the northern Andes (Willmott, 2003b). Remarkably similar dorsal wing patterns among sympatric *Adelpha* and *Adelphina* species have been hypothesized to result from evasive mimicry (Mallet & Singer, 1987; Willmott, 2003b; Páez et al., 2021; Páez et al., 2026), where conspicuous coloration and strong, erratic flight signal unprofitability to predators.

In this study, we investigate the drivers that shape *Adelpha* and *Adelphina* communities in the Andes of Ecuador, one of the most biodiverse regions on Earth (Myers et al., 2000), by assessing the phylogenetic structure of these communities and how it relates to biotic and abiotic factors, such as evasive mimicry and altitude. Based on previous studies, our primary predictions are: i) *Adelpha* and *Adelphina* communities will exhibit phylogenetic clustering, and phylogenetic differentiation between communities will correlate with their altitudinal distance, reflecting the strong influence of altitude-related abiotic conditions on multiple aspects of butterfly physiology and ecology; ii) phenotypically similar species will show a pattern of co-occurrence more significant than expected by chance, consistent with selection for local colour pattern convergence and local benefits of Müllerian mimicry; and iii) we predict a significant association between colour pattern and altitude, after controlling for phylogenetic relatedness among species, resulting from mimicry shaping broad-scale altitudinal niches over evolutionary time.

## MATERIALS AND METHODS

### Phylogeny

To examine the phylogenetic and mimicry structure of communities for the *Adelpha* and *Adelphina* species distributed in Ecuador, we generated a time-calibrated phylogeny using BEAST v1.10.5 (Baele et al., 2025), based on the subspecies-level maximum likelihood tree of Páez V et al. (2026). The phylogeny was pruned to match our incidence (71 taxa) and abundance (59 taxa) datasets (Figure 1). Details of phylogenetic reconstruction and the resulting trees are provided in Text S1, Figure S1, S2 and S3.

**Figure 1.**
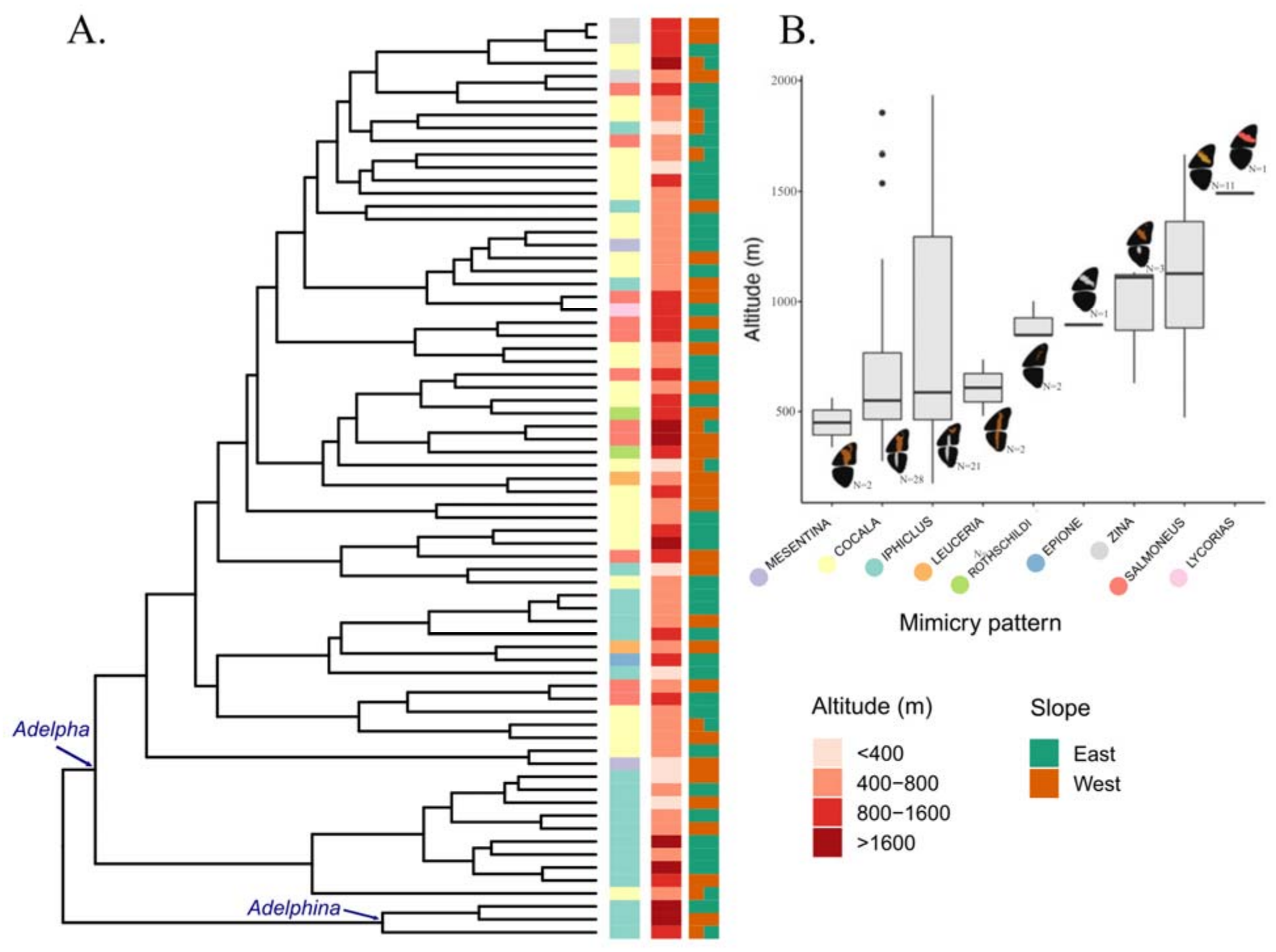
A) Phylogeny of 71 Ecuadorian limenitidine taxa (*Adelpha* + *Adelphina*). Mimicry patterns for each taxon are indicated in the first column; altitude interval based on the mean altitude per taxon is shown in the second column; and Andes slope is shown in the third column. B) Altitudinal distribution of mimicry patterns for taxa occurring in Ecuador. The number of species per mimicry pattern is shown.

### Abundance and incidence dataset

We analysed two datasets, referred to as incidence and abundance (Table 1). The incidence dataset (presence/absence of species across sampling sites, derived from geolocalized occurrence records) was compiled from fieldwork and museum research. It comprises 41 sites (26 and 15 from the East and West slopes of the Andes, respectively) and 72 taxa (species and subspecies) belonging to 57 species: 69 taxa from 55 *Adelpha* species and three taxa from two *Adelphina* species, representing 97% of the neotropical limenitidine species known from Ecuador (Willmott 2003b). The abundance dataset was extracted from a database of standardized monitoring events conducted by KRW and collaborators, from 2005 to 2019 in Ecuador. This dataset comprises 2412 individuals from eight sites (four from each slope of the Andes) and 60 taxa (species and subspecies) belonging to 47 species: 57 taxa from 45 *Adelpha* species and three taxa from two *Adelphina* species. Details on the sampling protocol, sampling effort and list of missing taxa is available in Text S2.

**Table 1.** Abundance (Ab) and incidence (In) datasets. Sites sampled, altitude, species richness, mimicry richness (number of colour patterns) and total number of individuals collected in each site in the abundance dataset.

| **Slope** | **Site** | **Province** | **Alt (m)** | **Sp. richness** |  | **Mim. richness** |  | **Nb ind.** |
|  |  |  |  | *Ab* | *In* | *Ab* | *In* | *Ab* |
|---|---|---|---|---|---|---|---|---|
| **EAST** | Anangu | Orellana | 225 | 13 | 20 | 3 | 4 | 47 |
|  | Yasuni | Orellana | 250 | 24 | 25 | 4 | 5 | 1037 |
|  | Tiputini Biodiversity Station | Orellana | 300 |  | 17 |  | 4 |  |
|  | Yaupi | Morona Santiago | 385 |  | 12 |  | 3 |  |
|  | Chichicorrumi | Napo | 450 |  | 19 |  | 4 |  |
|  | Apuya | Napo | 600 |  | 20 |  | 4 |  |
|  | Finca San Carlo | Napo | 600 |  | 18 |  | 4 |  |
|  | Pimpilala | Napo | 600 |  | 23 |  | 5 |  |
|  | Bomboiza | Morona Santiago | 817 |  | 10 |  | 4 |  |
|  | Lumbaquí | Sucumbíos | 917 |  | 15 |  | 4 |  |
|  | Km 25 Puyo-Tena Rd | Pastaza | 938 |  | 15 |  | 5 |  |
|  | Shell | Pastaza | 1040 |  | 12 |  | 6 |  |
|  | Chorillos | Zamora Chinchipe | 1150 |  | 13 |  | 5 |  |
|  | Topo | Tungurahua | 1309 |  | 11 |  | 5 |  |
|  | Km 49 Tena-Loreto | Napo | 1310 |  | 8 |  | 4 |  |
|  | Río Palmar | Sucumbíos | 1325 |  | 9 |  | 4 |  |
|  | Zamora | Zamora Chinchipe | 1439 |  | 7 |  | 4 |  |
|  | Wild Sumaco | Napo | 1500 | 10 | 10 | 5 | 5 | 589 |
|  | Río Abaníco | Morona Santiago | 1625 |  | 14 |  | 5 |  |
|  | Machay | Tungurahua | 1687 |  | 7 |  | 4 |  |
|  | San Ramón | Zamora Chinchipe | 1735 |  | 8 |  | 4 |  |
|  | Río Sucio | Sucumbíos | 1800 |  | 8 |  | 4 |  |
|  | Arcoiris | Zamora Chinchipe | 2013 | 6 | 6 | 4 | 4 | 28 |
|  | El Arrayan | Napo | 2021 |  | 4 |  | 4 |  |
|  | San Andrés | Zamora Chinchipe | 2056 |  | 5 |  | 4 |  |
|  | El Garrapatal | Carchi | 2150 |  | 2 |  | 2 |  |
| **WEST** | Lalo Loor | Manabí | 31 |  | 3 |  | 2 |  |
|  | La Chiquita | Carchi | 50 |  | 6 |  | 3 |  |
|  | Tundaloma | Esmeraldas | 100 |  | 7 |  | 3 |  |
|  | San Francisco | Esmeraldas | 177 |  | 14 |  | 4 |  |
|  | La Punta | Esmeraldas | 300 |  | 9 |  | 5 |  |
|  | El Durango | Esmeraldas | 350 | 13 | 18 | 4 | 6 | 43 |
|  | Canande | Esmeraldas | 389 | 18 | 18 | 6 | 6 | 499 |
|  | Tinalandia | Pichincha | 695 |  | 6 |  | 5 |  |
|  | Alluriquin | Pichincha | 745 |  | 7 |  | 5 |  |
|  | Chuchuvi | Esmeraldas | 812 |  | 20 |  | 7 |  |
|  | Lita ridge | Carchi | 852 |  | 24 |  | 6 |  |
|  | Mashpi | Pichincha | 878 | 13 | 12 | 6 | 6 | 124 |
|  | Los Cedros | Imbabura | 1341 | 9 | 9 | 5 | 5 | 45 |
|  | Tandapi | Pichincha | 1594 |  | 5 |  | 3 |  |
|  | Santa Rosa Golondrinas | Carchi | 1667 |  | 9 |  | 4 |  |

Taxa were classified into nine distinct colour patterns (based on wing pattern similarity, irrespective of spatial co-occurrence), following the classification established for both genera (Ebel et al., 2015; Willmot 2003a; see also Páez V et al., 2026) (Figure 1), and are referred to by the name of a representative species (e.g., the mimicry complex COCALA is a reference to *Adelpha cocala*). Among the thirteen species containing two subspecies, five harbour two distinct colour patterns, and one contains three subspecies split across two patterns.

### Statistical Analyses

Phylogenetic and mimicry structure analyses were performed i) across all communities, irrespective of the side of the Andes, ii) across communities within each of the East and West slopes of the Andes, and iii) across the Andes, i.e., between East and West slopes, each of them being considered as a single community (see Table 1). All the analyses were performed in *R* version 4.4.2.

### Community structure, mimicry and altitude across all communities

#### Phylogenetic Structure of Communities and Altitude

To assess phylogenetic structure we used a modified version (Doré et al., 2023) of the community differentiation index of Hardy & Senterre (2007), *I_ST_, P_ST_* and Π*_ST_*, which are analogous to the *F_ST_* and *G_ST_* index used in population genetics and partition species and phylogenetic diversity within and among communities. *I_ST_* does not consider phylogenetic information and uses only species identity and abundances, thus expressing species differentiation between sites. *P_ST_* and Π*_ST_* uses relative abundance (number of individuals per taxa per site) and incidence data (presence/absence per taxa per site), respectively, and phylogenetic distances among species and thus expresses phylogenetic differentiation. We performed permutations of taxa (999 times) on the tips of the whole phylogeny to test if *I_ST_* differs from *P_ST_* and Π*_ST_* i.e., phylogenetic structure accounting for taxonomic structure. *P_ST_* = *I_ST_* indicates no phylogenetic community structuring, *P_ST_* > *I_ST_*; or Π*_ST_* > 0 indicates phylogenetic clustering, whereas *P_ST_* < *I_ST_*; or Π*_ST_* < 0 indicates phylogenetic overdispersion.

To test how phylogenetic structure relates to altitude, we performed partial Mantel tests (following Chazot et al., 2014) to assess the relationship between pairwise indices (*P_ST_* or Π*_ST_*) and altitudinal distances between pairs of communities considering a possible confounding effect of geographic distances. We evaluated correlations with the non-parametric Spearman’s rho index (ρM).

#### Mimicry Structure of Communities

To test whether mimicry differentiation relates to altitudinal distances, we performed partial Mantel tests (as in Chazot et al., 2014) between pairwise *I_ST_* using colour patterns instead of taxa and pairwise altitudinal distances, while accounting for geographical distances, using non-parametric Spearman’s rho index (ρM). *I_ST_* for colour patterns was calculated by using the number of individuals (abundance dataset) or taxa (incidence dataset) in each ring as the measure of abundance. Thus, *I_ST_* represents mimicry differentiation among communities, and a high *I_ST_* reflects the spatial clustering of co-mimetic taxa within communities.

As a complementary approach, we computed pairwise Bray-Curtis distances (*vegan* R package) to test if phenotypically similar taxa exhibit higher spatial overlap than expected by chance (following Doré et al., 2023). We permuted colour patterns among taxa to compare observed mean distances against a null distribution across abundance and incidence datasets, analysing data both globally and per colour pattern.

#### Altitude and Mimicry: Phylogenetic Signal and Test for Association

We estimated the degree of phylogenetic signal of these traits using the ii) *Mean pairwise Phylogenetic Distance (MPD)* for colour pattern, and ii) Blomberg’s K (Blomberg et al., 2003) for altitude. Then, we tested whether colour pattern and altitudinal niche were associated more often than predicted by the phylogenetic relatedness of species using different approaches and metrics: i) *Mean Altitudinal Distance (MAD)*, ii) *Phylogenetic Kruskal Wallis & pairwise Wilcoxon,* both approaches using simulated evolution of altitudinal niches on the phylogeny (simulations described in Text S3). For colour pattern analyses, we only considered mimicry rings that harbour more than three taxa. These analyses are detailed below.

##### Phylogenetic signal for altitude and mimicry

Mean pairwise phylogenetic distance values among putative co-mimetic taxa were computed and then compared to a null distribution model representing a scenario with no phylogenetic signal, generated via species random permutations (999 times) on the tips of the phylogeny across colour patterns. A phylogenetic signal for colour patterns is detected if the observed MPD value is significantly lower than that observed in the null distribution (one-tailed test, α = 0.05). For altitude, an observed value from Blomberg’s K not significantly different from one indicates character evolution under a Brownian motion model, while higher value shows phylogenetic conservatism.

##### Mean altitudinal distance - MAD

These analyses provided insights into how convergent (or divergent) are altitudinal niches across species of the same colour pattern. We computed and compared the mean altitudinal distance (MAD) between co-mimics from the observed (MAD_Obs_) and simulated values (MAD_Sim_) data (see Text S5). A value of MAD_Obs_ lower (or higher) than 97.5% MAD_Sim_ indicates that putative co-mimics are altitudinally clustered (or overdispersed) more than expected from the phylogeny (two-tailed test, α = 0.05). MAD was calculated across all and for each mimicry ring in both abundance and incidence datasets.

##### Phylogenetic Kruskal-Wallis & Wilcoxon tests

To assess whether colour patterns occupy different altitudinal niches while accounting for phylogenetic relatedness, first we performed a phylogenetic Kruskal-Wallis test (using simulated altitudinal niches; see Text S3). We compared the observed Chi-square_Obs_ of the test to the distribution of the simulated values Chi-square_Sim_. A significantly higher Chi-square_Obs_ than 95% of the Chi-square_Sim_ values (one-tailed test) indicates a stronger association between altitudinal niche and mimicry than expected by phylogenetic relationships alone. Second, we conducted pairwise Wilcoxon tests comparing W_Obs_ and W_Sim_ statistics following the same rationale. We only included colour patterns with more than three taxa (COCALA [abundance N=23; incidence N=28], IPHICLUS [abundance N=16; incidence N=21], SALMONEUS [abundance N=8; incidence N=11]).

### Community structure, mimicry and altitude within and across slopes of the Andes

To investigate drivers of community structure at a finer spatial scale i.e., within and across the Andes, we repeated the analyses for phylogenetic structure and selected analyses for mimicry structure. Firstly, we conducted separate analyses for each slope (i.e., East and West) to contrast the patterns observed per slope. Secondly, we considered each slope as a single, large community, and performed the same analyses on this two-community system. These analyses allowed us to assess both patterns of community structure within each side of the slope and large-scale differences in community composition across the Andes. The number of sampling sites per slope on the abundance dataset was too low to perform statistical analyses thus these analyses were conducted using the incidence dataset only.

## RESULTS

### Community structure, mimicry and altitude across all communities’ level

#### Phylogenetic Structure of Communities and Altitude

Across the eight sites of the abundance dataset, the observed *P_ST_* value was lower than 97.5% of the values obtained from randomisations (I*_ST=_* 0.227; *P_STobs_*= 0.190; CI*_rand_* 5-95% = 0.194-0.264, p = 0.022), indicating phylogenetic overdispersion. However, the Π*_ST_* value, calculated across the 41 sites of the incidence dataset, was not significantly different from 0 (Π*_STobs_* = -0.009; CI*_rand_* 5-95% = -0.014 - 0.002, p = 0.158), but tended to be on the low side, also consistent with a pattern of overdispersion. Partial Mantel tests showed a significant positive relationship of pairwise *P_ST_* (ρM = 0.373, CI upper 95% = 0.288, p = 0.018) and Π*_ST_* (ρM = 0.449, CI upper 95% = 0.079, p = 0.001) with altitude, independently of geographic distance (see Table 2, Table S1), indicating phylogenetic differentiation across the altitudinal gradient.

**Table 2.**
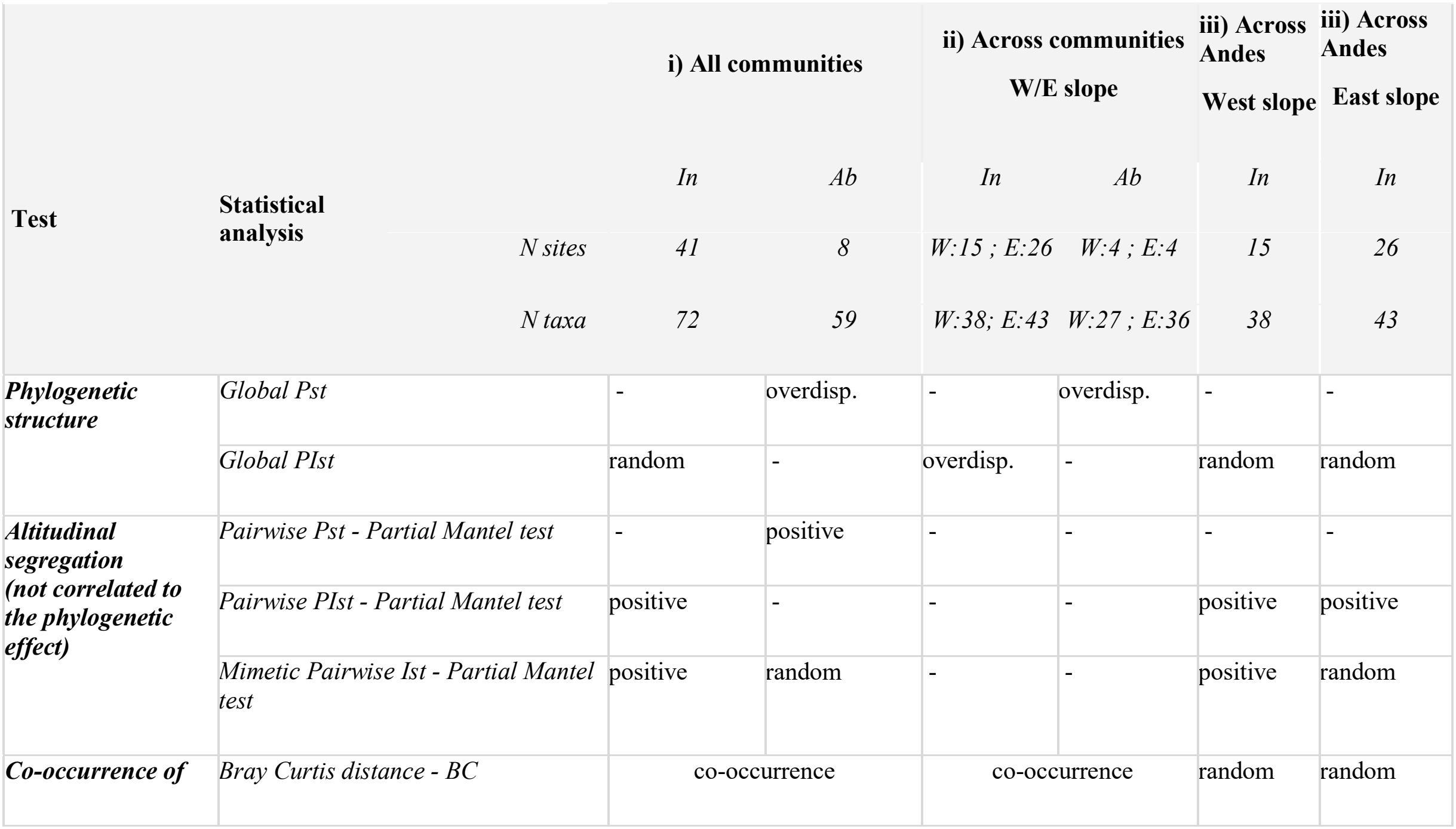
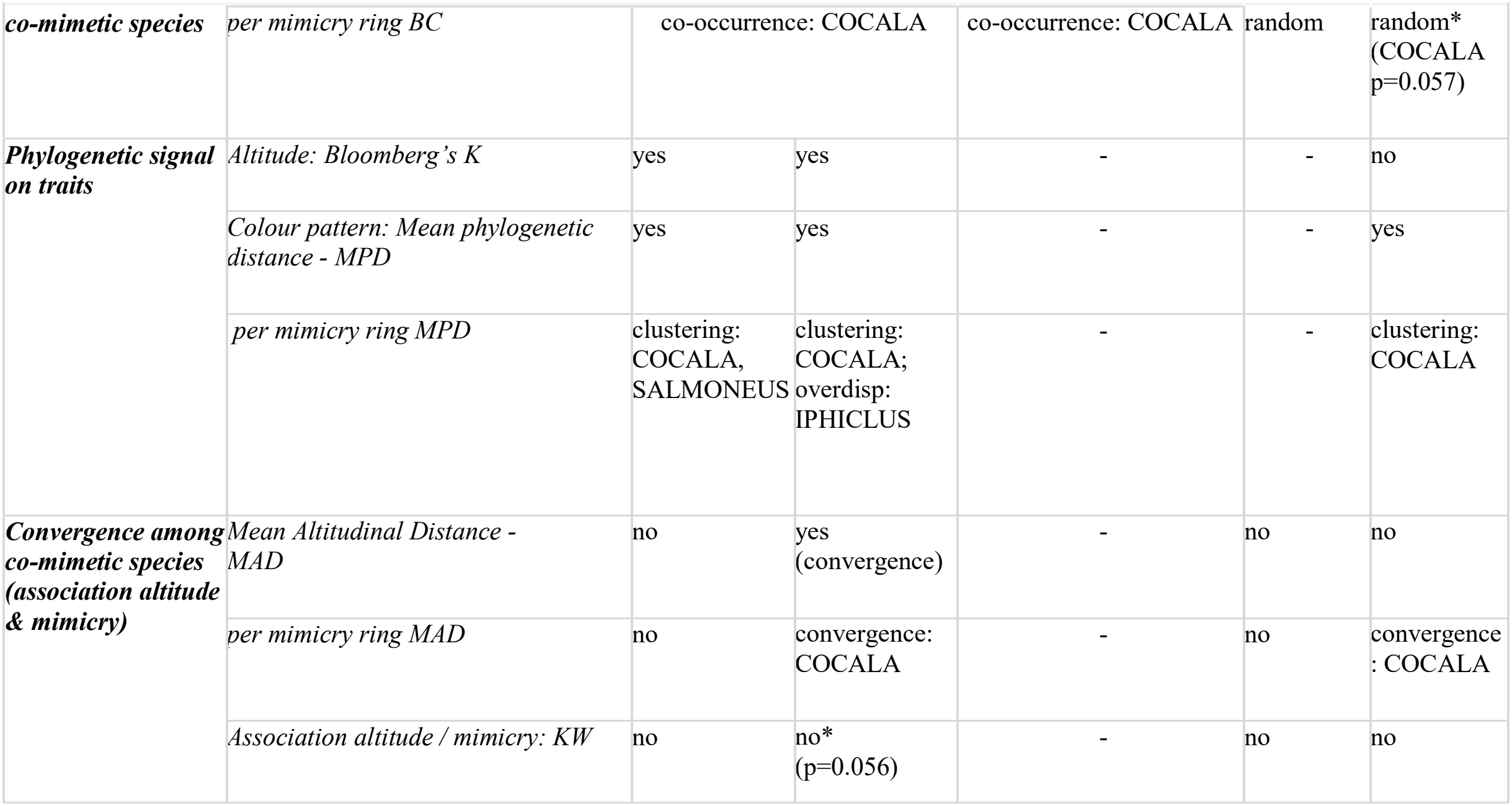
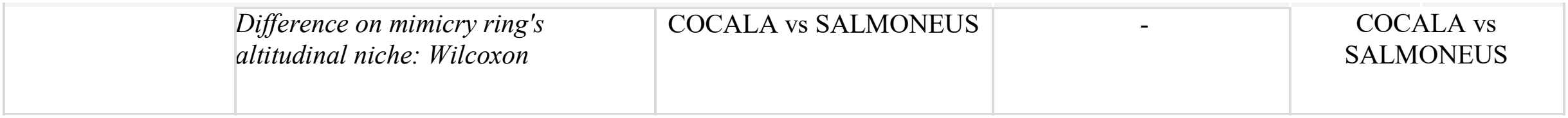
Summary of results for all analyses examining community structure in neotropical limenitidines: i) across all communities, irrespective of the side of the Andes, ii) across communities within each of the East (E) and West (W) slopes of the Andes, and iii) across the Andes, i.e., between East and West slopes, each of them being considered as a single community. Incidence (In), abundance (Ab).

| **Test** | **Statistical analysis** |  | **i) All communities** |  | **ii) Across communities<br>W/E slope** |  | **iii) Across Andes<br>West slope** | **iii) Across Andes<br>East slope** |
|  |  |  | *In* | *Ab* | *In* | *Ab* | *In* | *In* |
|  |  | *N sites* | *41* | *8* | *W:15 ; E:26* | *W:4 ; E:4* | *15* | *26* |
|  |  | *N taxa* | *72* | *59* | *W:38; E:43* | *W:27 ; E:36* | *38* | *43* |
|---|---|---|---|---|---|---|---|---|
| ***Phylogenetic structure*** | *Global Pst* |  | - | overdisp. | - | overdisp. | - | - |
|  | *Global PIst* |  | random | - | overdisp. | - | random | random |
| ***Altitudinal segregation<br>(not correlated to the phylogenetic effect)*** | *Pairwise Pst - Partial Mantel test* |  | - | positive | - | - | - | - |
|  | *Pairwise PIst - Partial Mantel test* |  | positive | - | - | - | positive | positive |
|  | *Mimetic Pairwise Ist - Partial Mantel test* |  | positive | random | - | - | positive | random |
| ***Co-occurrence of*** | *Bray Curtis distance - BC* |  | co-occurrence |  | co-occurrence |  | random | random |
| ***co-mimetic species*** | *per mimicry ring BC* |  | co-occurrence: COCALA |  | co-occurrence: COCALA |  | random | random* (COCALA p=0.057) |
| ***Phylogenetic signal on traits*** | *Altitude: Bloomberg’s K* |  | yes | yes | - |  | - | no |
|  | *Colour pattern: Mean phylogenetic distance - MPD* |  | yes | yes | - |  | - | yes |
|  | *per mimicry ring MPD* |  | clustering: COCALA, SALMONEUS | clustering: COCALA; overdisp: IPHICLUS | - |  | - | clustering: COCALA |
| ***Convergence among co-mimetic species (association altitude & mimicry)*** | *Mean Altitudinal Distance -<br>MAD* |  | no | yes (convergence) | - |  | no | no |
|  | *per mimicry ring MAD* |  | no | convergence: COCALA | - |  | no | convergence: COCALA |
|  | *Association altitude / mimicry: KW* |  | no | no*<br>(p=0.056) | - |  | no | no |
|  | *Difference on mimicry ring's altitudinal niche: Wilcoxon* |  | COCALA vs SALMONEUS |  | - |  | COCALA vs SALMONEUS |  |

#### Mimicry Structure of Communities

Globally, co-mimetic taxa co-occur more often than expected at random, with a lower mean BC distance than simulated (abundance dataset: BC*_obs_* = 0.849, BC*_sim_*= 0.907, CI lower 5%= 0.890, p = 0.001; incidence dataset: BC*_obs_*= 0.801, BC*_sim_* = 0.826, CI lower 5%= 0.807, p = 0.014) (see Table 2, and Table S2).

Within-mimicry ring analyses (COCALA, IPHICLUS and SALMONEUS) showed that only co-mimetic taxa belonging to COCALA significantly co-occur more often than expected at random (abundance dataset: BC*_obs_* = 0.815, BC*_sim_* = 0.907, CI lower 5% = 0.874, p = 0.000; incidence dataset: BC*_obs_* = 0.758, BC*_sim_* = 0.826, CI lower 5% = 0.782, p = 0.001).

Partial Mantel tests showed that mimetic differentiation (pairwise I*_ST_*) across sites is positively related with altitudinal distance, independently of geographic distance, indicating mimicry differentiation with altitude, but only for the incidence data set (ρM = 0.307, CI upper 95% = 0.087, p= 0.001) (Figure 2E, 2F, Table 2, and Table S3).

**Figure 2.**
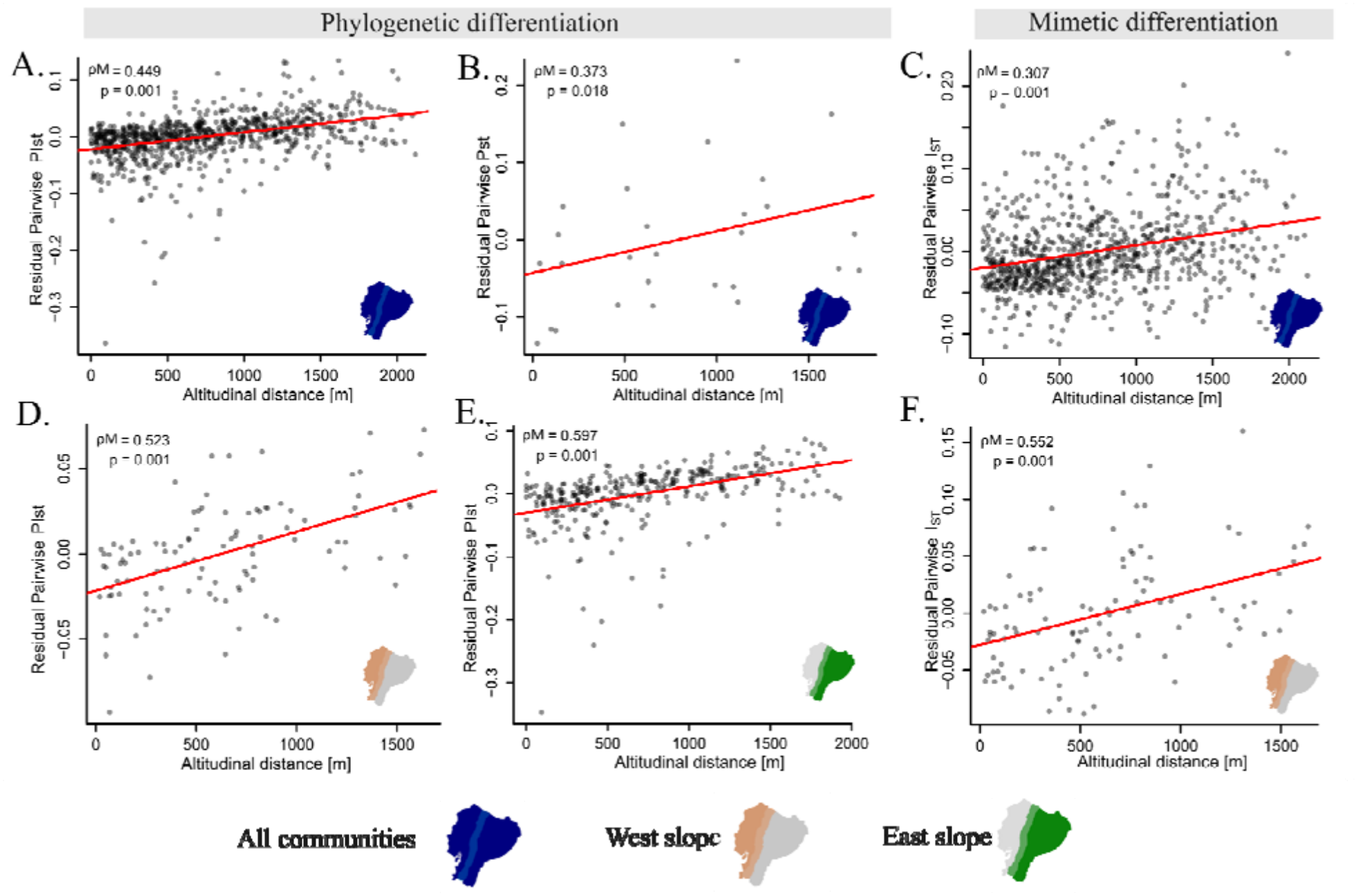
Phylogenetic and mimetic differentiation associated with altitude. Plots showing the relationship among the residuals of the regression of pairwise P_ST_ or Π_ST_ by geographic distances and the pairwise altitudinal distances among communities (only significant results). Plots from the whole dataset analyses Π_ST_ (A) and P_ST_ (B). Plots from the Π_ST_ West (D) and East (E) slopes. Plots showing the relationship among mimetic differentiation (residuals of the regression of pairwise I_ST_ by geographic distances and the standardised pairwise altitudinal distances among communities. Whole dataset: I_ST_ incidence (C) and I_ST_ West (F).

#### Phylogenetic Signal for Altitude and Mimicry

##### Mean pairwise Phylogenetic Distance MPD and Blomberg’s K tests

We tested whether the observed pattern of mimicry segregation along an altitudinal gradient (Figure 1B) reflects shared ancestry, or adaptive convergence. Blomberg’s K test and MPD analysis indicated phylogenetic signal on both altitudinal niche (abundance: K*_obs_* = 0.496, upper CI 95% = 0.419, p = 0.012; incidence: K*_obs_* = 0.538, upper CI 95% = 0.395, p = 0.001) and mimicry patterns (abundance: MPD*_obs_* = 23.98, MPD lower CI 5% = 24.6, p = 0.008; incidence: MPD*_obs_* = 24.65, MPD lower CI 5% = 25.54, p = 0.001) (see Table 2, and Table S4). MPD analyses within mimicry rings (COCALA, IPHICLUS, SALMONEUS) showed a significant phylogenetic signal in the distribution of their mimicry colour patterns in the phylogeny for the COCALA (both data sets), SALMONEUS (only incidence data set), and IPHICLUS (only abundance data set) mimicry rings (see Table 2, and Table S4).

The IPHICLUS mimicry ring showed no phylogenetic signal. Instead, MPD between taxa harbouring IPHICLUS patterns was significantly higher than 97.5% of the values in the null distribution (only in the abundance data set), indicating that co-mimetic taxa are more distantly related than random pairs of taxa (see Table 2, and Table S4).

##### Mean altitudinal distance – MAD

Since we found a phylogenetic signal in both traits, we assessed whether the similarity in altitudinal niche among co-mimetic taxa was due to shared ancestry or to convergent evolution. Globally, MAD analyses showed that altitudinal niches were significantly convergent among co-mimetic taxa, but only for the abundance data set (MAD*_obs_* = 0.771, CI 5-95% = 0.875;1.077, p = 0.002) (incidence: MAD*_obs_* = 0.943, CI 5-95% = 0.872;1.055, p = 0.280). Analyses per mimicry ring (COCALA, IPHICLUS, SALMONEUS) indicated convergence in altitudinal niche among co-mimetic taxa only for COCALA (abundance: (MAD*_obs_* = 0.525, CI 5-95% = 0.763;1.184, p = 0.001; incidence: no significant) (see Table 2, and Table S5).

##### Phylogenetic Kruskal-Wallis & Wilcoxon tests

Comparison between the observed and simulated Chi-square statistics extracted from the Kruskal - Wallis test showed that, globally, the association between mimicry and altitudinal niche is not stronger than expected under a neutral evolution model, although it is almost significant for the abundance dataset (Chi-square*_sim_* = 3.336; Chi-square*_obs_* = 9.888, upper CI 95%= 9.642, p = 0.056). Yet, the pairwise Wilcoxon test at the mimicry ring level indicated that the altitudinal niche of co-mimetic taxa is significantly different between COCALA and SALMONEUS in both datasets (abundance: Chi-square*_obs_* = 27.50, CI 5-95% = 56.0; 129.0 p = 0.003; incidence: Chi-square*_obs_* = 65.00, CI 5-95% = 99.0; 205.0, p= 0.005), but not between COCALA and IPHICLUS; nor SALMONEUS and IPHICLUS (see Table 2, and Table S6).

### Community structure, mimicry and altitude within and across slopes of the Andes

#### Phylogenetic Structure of Communities

When considering each slope as a community and testing for patterns between these two communities, the analysis showed phylogenetic overdispersion of species between West and East communities (abundance: *I_ST_* = 0.201, *P_STobs_*= 0.116, CI 5-95% = 0.141; 0.273, p = 0.01; incidence: Π*_STobs_*= -0.009, CI 5-95% = -0.006; 0.010, p = 0.006) (see Table 2, and Table S1).

When assessing the phylogenetic structure on either side of the Andean slope, i.e., West or East, we found that on both slopes, communities are not phylogenetically structured: West: Π*_STobs_* = 0.007; CI 5-95% = -0.014; 0.015, p = 0.197; East: Π*_STobs_* = -0.004; CI 5-95% = -0.014; 0.019, p = 0.414 (see Table 2, and Table S1). Yet, the detailed analysis using Partial Mantel tests showed a significant positive relationship between pairwise Π*_ST_* and altitude, independently of geographic distance, in both West (ρM = 0.523, CI upper 95% = 0.191, p = 0.001) and East (ρM= 0.597, CI upper 95% = 0.108, p = 0.001) slopes, consistent with phylogenetic differentiation across the altitudinal gradient (Figure 2C, 2D, Table 2, and Table S1).

#### Mimicry Structure of Communities

Bray-Curtis distance analyses between West and East communities showed a pattern of co-occurrence of co-mimetic taxa (abundance: BC*_obs_* = 0.763, CI lower 5% = 0.766, p = 0.038; incidence: BC*_obs_*= 0.420, CI lower 5% = 0.431, p = 0.021), meaning that the communities of the two sides of the Andes are differentiated with regard to mimicry. Per mimicry ring analyses showed only significant co-occurrence of co-mimetic taxa belonging to the COCALA mimicry ring (abundance dataset: BC*_obs_* = 0.753, BC*_sim_* = 0.790, CI lower 5% = 0.752, p = 0.033 incidence dataset: BC*_obs_* = 0.370, BC*_sim_* = 0.458, CI lower 5% = 0.398, p = 0.012) (see Table 2, and Table S2).

For separate analyses on either West or East slope, there were no significant results for the global Bray-Curtis distance analyses. Per mimicry ring analyses showed no significant results for co-occurrence of co-mimetic taxa on either slope (see Table 2, and Table S2). Mimicry differentiation (Mantel - pairwise I_ST_) was positively related with altitudinal distance for the West slope community, independently of geographic distance (ρM= 0.552, CI upper 95% = 0.253, p = 0.001), but not for the East slope (ρM= 0.075, CI upper 95% = 0.109, p = 0.112) (see Figure 2G, 2H, Table 2, and Table S3).

#### Phylogenetic Signal for Altitude and Mimicry in the East and West slopes of the Andes

##### Mean pairwise Phylogenetic Distance MPD and Blomberg’s K tests

We found a significant phylogenetic signal in altitudinal niche only for the West slope community (K*_obs_* = 0.824, upper CI 95% = 0.634, p = 0.006), and for mimicry patterns only for the East slope community (MPD*_obs_* = 24.52, MPD lower 5% = 25.51, p = 0.003). MPD within mimicry rings showed no phylogenetic signal in the distribution of mimicry patterns (see Table 2, and Table S4)

##### Mean altitudinal distance – MAD

For analyses focusing on either West or East slope, we found that globally, altitudinal niches among co-mimetic taxa do not differ from those simulated in both slopes: West MAD*_obs_* = 0.995, CI 5-95% = 0.838; 1.115, p = 0.513; East MAD*_obs_* = 0.911, CI 5-95% = 0.894;1.093, p = 0.078.

Per mimicry ring analyses showed that only COCALA shows significant convergence in altitudinal niche among co-mimetic taxa in the East slope (MAD*_obs_* = 0.815, CI 5-95% = 0.822; 1.175, p = 0.043) (see Table 2, and Table S5).

##### Kruskal Wallis & Wilcoxon tests

Globally, the altitudinal niche of co-mimetic taxa is not explained by mimicry ring membership when both slopes West and East are analysed separately. Phylogenetic pairwise Wilcoxon tests at the mimicry ring level indicated that altitudinal niche of co-mimetic taxa from West slope and East slope is significantly different between COCALA and SALMONEUS (West slope: W*_obs_*= 12.0, CI 5-95% = 17.0; 49.0, p = 0.016; East slope: W*_obs_* = 28.0, CI 5-95% = 38.0; 94.0, p = 0.015) but not between SALMONEUS and IPHICLUS and COCALA and IPHICLUS (see Table 2, and Table S6).

## DISCUSSION

### Phylogenetic structure of communities, mimicry, and altitudinal clustering

Our first prediction, that *Adelpha* and *Adelphina* communities should be phylogenetically clustered, proved to be only partially correct. In fact, we observed a global pattern of random or slightly overdispersed phylogenetic structure in *Adelpha* and *Adelphina*, which does, however, obscure a finer structure across altitudinal gradients. When looking at the relationship between phylogenetic structure and altitude, we found that phylogenetic differentiation correlates positively with altitudinal differences, meaning that communities are phylogenetically clustered by altitude despite being overall overdispersed. This is not surprising since butterfly species and communities are dependent on ambient temperature and humidity (Hawkins, 2010; Hawkins & DeVries, 2009), both of which are strongly correlated with altitude. Because colonizing a new altitudinal niche requires adapting to novel climatic conditions, altitude likely acts as an environmental filter; it selects for lineages harbouring specific physiological adaptations to the climatic conditions encountered at those altitudes, ultimately leading to communities that are phylogenetically clustered along the altitudinal gradient. Although some counter examples have been reported (e. g., Hall, 2005; Willmott et al., 2001), similar patterns have been documented in temperate butterflies where temperature limits species richness (Hawkins, 2010) and phylogenetic diversity (Pellissier et al., 2013). Likewise, in the same environment as in our study, the Andes, Chazot et al. (2014) and (Fougeray et al., 2026) showed that ithomiine butterfly communities are strongly structured along altitudinal gradients, with phylogenetic differentiation between sites at different elevations, and increasing clustering at higher elevations. In *Adelpha* and *Adelphina*, the sharp decrease in species richness at high altitudes (Willmott, 2003b) further suggests that altitude acts as a strong filter limiting species distributions. Altitude could be particularly constraining for evasive butterflies; their powerful flight imposes strict physiological thermal demands, requiring sufficiently high temperatures to trigger and maintain fast flight (Srygley & Chai, 1990). However, species distribution along altitudinal gradients might be influenced by biotic factors as well, such as host plant availability (Hodkinson, 2005). Since many *Adelpha* species are relatively specialized in their larval host plants (Torres, 2021; Willmott, 2003b), the altitudinal distribution of their host plants likely represents a significant constraint on their community composition (Hodkinson, 2005).

Interestingly, when comparing West and East slopes, we found that species pools on each side are phylogenetically overdispersed (species within the same slope are on average more distantly related than are species from opposite slopes). Under a hypothetical scenario of allopatric speciation in *Adelpha* and *Adelphina,* such a pattern could emerge either via dispersal (e.g., from one side of the Andes to the other, followed by speciation; or via vicariance (e.g., separation of continuous populations driven by the uplift of the northern Andes and further speciation). Similar processes involving allopatric speciation during Andean uplift have been suggested to shape diversification in other Andean butterfly groups (e.g., Ithomiini (De-Silva et al., 2016; Elias et al., 2009); *Morpho* Fabricius (Blandin & Purser, 2013; Chazot et al., 2021). Willmott (2003a) explored slope-specific biogeographic patterns in the Ecuadorian Andes for *Adelpha* and *Adelphina* species and also compared western Ecuador with the Costa Rica/west Panama communities (the Trans Andean and Chiriquí biogeographic regions). He did not find strong evidence for the Andean orogeny as a vicariant event contributing to speciation in either lowland or montane species. Although it remains unclear whether species have crossed over or dispersed around the northern Andes, our results suggest that montane species have evolved over a relatively long time period from numerous lineages; however, the distribution of species (even for sister or closely related species), on either Andean slope is a relatively recent phenomenon.

Migrating lineages could come from a variety of sources: i) from different adjacent regions (e.g., *Adelpha juanna* [Andes] / *Adelpha erymanthis* [Central America]); ii) from adjacent elevations within the same slope (e.g., *Adelpha argentea* [high-elevation] / *Adelpha shuara* [mid-elevation]; *Adelpha zina* [mid-elevation] / *Adelpha jordani* [lowland]); iii) from the same slope at the same elevation (*Adelpha levona* / *Adelpha rothschildi*). Nevertheless, the last two of these mechanisms, which would result in phylogenetic clustering within slopes, seem to be relatively rare since we did not detect an overall pattern of phylogenetic clustering. Instead, species at a particular elevation on a given slope likely have a variety of origins (from different montane regions, different elevations, etc.) which may explain the phylogenetic overdispersion observed within slopes. Furthermore, because most *Adelpha* and *Adelphina* have a relatively large geographic distribution, assemblages on opposite slopes at the same elevation often include the same species (usually represented by different subspecies) or their sister species. For example, the closely related species *Adelpha epione* and *Adelpha ethelda* replace each other on opposite slopes, while remaining distantly related to most other *Adelpha* species within their respective assemblages. A historical biogeographic approach with the now-available comprehensive phylogeny is needed to reveal spatio-temporal patterns of diversification and examine the origins of *Adelpha* and *Adelphina* in more detail.

Finally, the near absence of phylogenetic structure at a broader scale may result from two different processes acting simultaneously: phylogenetic overdispersion across slopes, and clustering due to altitudinal filtering within slope. Such opposing patterns may cancel or compensate each other, producing an apparent lack of overall community structure (Hardy & Senterre, 2007).

### Weak selection for convergence in evasive mimicry?

Co-occurrence of co-mimetic species and association between altitudinal or climatic niche and mimicry beyond that expected given the phylogeny have been reported in classical Müllerian mimetic butterflies such as Ithomiini (Chazot et al., 2014; Doré et al., 2023) and Heliconiini (Pérochon et al., 2025). Our second prediction, that co-mimetic *Adelpha* and *Adelphina* should also co-occur more often than expected at random, and our third prediction, that mimicry should show an association with altitude stronger than that predicted by the phylogeny, proved to be partly correct. Globally, co-mimetic taxa tended to co-occur more often than expected by chance alone, but when looking at individual mimicry rings this pattern was only observed in the mimicry ring COCALA (out of three mimicry rings analysed, our analyses did not allow us to explore all the mimicry patterns due to some being represented only by too few taxa to perform the tests). Since COCALA is the most abundant mimicry ring (and second most species-rich pattern), it is likely that this mimicry ring may be driving the overall pattern. Regarding the third prediction, there was weak evidence for an association between mimicry and altitude after controlling for phylogenetic relationships, as such association was only detected in the East slope of the Andes in the incidence dataset, and across all communities in the abundance dataset, but in both cases the pattern seems to be driven by the mimicry ring COCALA, and its difference with SALMONEUS. The lack of clear pattern in the co-occurrence and association mimicry/altitude analyses may stem from structural and statistical limitations. For instance the IPHICLUS mimicry ring (the most species-rich mimicry ring) was inferred to be ancestral for *Adelpha* and *Adelphina* (Páez V et al., 2026) and is present in multiple lineages and sites, which limits the power of permutation based analyses (Gotelli & Graves, 1996). Consequently, the high frequency of this phenotype might mask underlying ecological or evolutionary signals that our current analytical framework is unable to statistically isolate.

Another explanation to the weaker patterns of co-occurrence and association mimicry/altitude detected here, compared to those detected in classical mimicry systems, could lie in the very processes underlying the two types of Müllerian mimicry. Because evasive and chemically defended species differ fundamentally in behaviour, morphology, and the mechanisms underlying predator avoidance, they may experience distinct selective pressures that generate distinct patterns of community structure with regard to mimicry. In a theoretical model (Ruxton et al., 2004) predicted that in an evasive system Müllerian mimicry is more likely to evolve when predators learn slowly. However, Páez et al. (2021) found the opposite, that predators seem to learn faster to avoid evasive than unpalatable prey, and also to generalise more broadly signals associated with evasiveness. Importantly, unlike in systems with chemical defences, predator education in evasive systems rarely entails death; on the contrary, the most successful evasive prey, which should elicit the fastest learning, do not die. According to classical Müllerian mimicry theory (Müller, 1879), the positive frequency-dependent selection that leads to convergence in warning signals but also to co-occurrence and ecological niche convergence (Gompert et al., 2011) arises from the mortality of prey during predator learning. As a consequence, selection for colour pattern convergence and co-occurrence might be weaker among evasive than unpalatable species. This may explain why convergence of colour patterns and co-occurrence of co-mimetic species is not as strong as in mimicry systems based on unpalatability (e.g., pervasive co-occurrence and sharing of climatic niche of ithomiine and heliconiine species with similar colour patterns was observed at a larger scale (Doré et al., 2023; Pérochon et al., 2025), and warrants further investigations.

## CONCLUSION

We assessed the phylogenetic structure of butterfly communities potentially involved in Müllerian mimicry interactions based on evasiveness. Our results show a weaker signal for phylogenetic clustering along altitudinal gradients and a degree of altitudinal segregation in mimicry, perhaps driven by environmental constraints, particularly thermal limitations affecting sustained flight in evasive prey. At a broader spatial scale, the lack of a clear global phylogenetic structure may result from the interaction between altitudinal clustering and overdispersion observed between Andean slopes. Finally, the weak evidence for co-occurrence of co-mimics patterns and adaptive associations with altitude may reflect relatively low predation-driven selection in evasive mimicry systems, where predator learning is rapid and rarely lethal. Overall, these results highlight the need for further research into the mechanisms underlying evasive mimicry and provide a basis for a better understanding of the evolutionary processes shaping these communities.

## ACKNOWLEDGEMENTS

We thank the Ecuadorian Ministry of Environment and the Instituto Nacional de Biodiversidad—INABIO for supporting this research over several years, most recently under permit MAATE-DBI-CM-2023-0298, with special thanks to Santiago Villamarín and Diego Inclán. EP is grateful to Senescyt (Programa Becas “Universidades de Excelencia”), for providing the doctoral scholarship, and Pontificia Universidad Católica del Ecuador (project QINV0445-IINV529010100) for providing financial support that allowed the preparation and writing of this manuscript. ME thanks the MNHN for supporting part of the field work with a grant of the ATM program (project ADELPHA). We are grateful to the administration and personnel of Mashpi Lodge and the Yasuní Scientific Station PUCE, particularly Carlos Morochz and Mateo Roldán at Mashpi, David Lasso and Carlos Padilla at Yasuní, to Euclides Aldaz, owner of El Durango, as well as Josef DeCoux† and Elisa Levy at Reserva Bosque Protector Los Cedros, for their continued logistical support, which was instrumental in facilitating this study. We also thank Carla Rubio, and Janeth Renteria for assistance in the field, and Raúl Aldáz for his contribution at El Durango. We thank to Andrew Neild for kindly providing the photograph of *Adelpha* used in the graphical abstract.

## DATA AVAILABILITY STATEMENT

The R scripts and datasets used to generate the results of this study will be made publicly available upon publication.

## REFERENCES

Alexandrou, M. A., Oliveira, C., Maillard, M., McGill, R. A. R., Newton, J., Creer, S., & Taylor, M. I. (2011). Competition and phylogeny determine community structure in Müllerian co-mimics. Nature, 469(7328), 84–89.

Aubier, T. G., & Elias, M. (2020). Positive and negative interactions jointly determine the structure of Müllerian mimetic communities. Oikos, 129(7), 983–997.

Aubier, T. G., Joron, M., Sherratt, T. N., Nonacs, P., & Bronstein, J. L. (2017). Mimicry among unequally defended prey should be mutualistic when predators sample optimally. Am. Nat., 189(3), 267–282.

Baele, G., Ji, X., Hassler, G. W., McCrone, J. T., Shao, Y., Zhang, Z., Holbrook, A. J., Lemey, P., Drummond, A. J., Rambaut, A., & Suchard, M. A. (2025). BEAST X for Bayesian phylogenetic, phylogeographic and phylodynamic inference. Nat. Methods, 22(8), 1653–1656.

Basu, D. N., Bhaumik, V., & Kunte, K. (2023). The tempo and mode of character evolution in the assembly of mimetic communities. Proc. Natl. Acad. Sci, 120(1), 2203724120.

Beccaloni, G. W. (1997). Vertical stratification of ithomiine butterfly (Nymphalidae: Ithomiinae) mimicry complexes: The relationship between adult flight height and larval host-plant height. Biol. J. Linn. Soc., 62(3), 313–341.

Blandin, P., & Purser, B. (2013). Evolution and diversification of Neotropical butterflies: Insights from the biogeography and phylogeny of the genus *Morpho* Fabricius, 1807 (Nymphalidae: Morphinae), with a review of the geodynamics of South America. Trop. Lepidoptera Res., 23(2), 62–85.

Blomberg, S. P., Garland, T. J., & Ives, A. R. (2003). Testing for phylogenetic signal in comparative data: behavioral traits are more labile. Evolution, 57(4), 717–745.

Chazot, N., Blandin, P., Debat, V., Elias, M., & Condamine, F. L. (2021). Punctuational ecological changes rather than global factors drive species diversification and the evolution of wing phenotypes in *Morpho* butterflies. J. Evol. Biol., 34, 1592–1607.

Chazot, N., Willmott, K. R., Endara, P. G. S., Toporov, A., Hill, R. I., Jiggins, C. D., & Elias, M. (2014). Mutualistic mimicry and filtering by altitude shape the structure of Andean butterfly communities. Am. Nat., 183(1), 26–39.

De-Silva, D. L., Elias, M., Willmott, K., Mallet, J., & Day, J. J. (2016). Diversification of clearwing butterflies with the rise of the Andes. J. Biogeogr., 43(1), 44–58.

Doré, M., Willmott, K., Lavergne, S., Chazot, N., Freitas, A. V. L., Fontaine, C., & Elias, M. (2023). Mutualistic interactions shape global spatial congruence and climatic niche evolution in Neotropical mimetic butterflies. Ecol. Lett., 26, 843–857.

Elias, M., Gompert, Z., Jiggins, C., & Willmott, K. (2008). Mutualistic interactions drive ecological niche convergence in a diverse butterfly community. PLoS Biol., 6(12), e300.

Elias, M., Joron, M., Willmott, K., Silva-Brandao, K. L., Kaiser, V., Arias, C. F., Pinerez, L. M., & Gomez, D. (2009). Out of the Andes: patterns of diversification in clearwing butterflies. Mol. Ecol., 18(8), 1716–1729.

Filotas, E., Grant, M., Parrott, L., & Rikvold, P. A. (2010). The effect of positive interactions on community structure in a multi-species metacommunity model along an environmental gradient. Ecol. Model., 221(6), 885–894.

Fougeray, R., Roy, A., Penager, C., Correa Pimpao, G., Mori Pezo, R., Charlet, L.-P., Page, N., Sculfort, O., Gallusser, S., Elias, M., & McClure, M. (2026). Repeated trends in altitudinal gradients of diversity: how habitat filtering and biotic interactions structure ecological communities. J. Anim. Ecol., 95, 1672–1685.

Gompert, Z., Willmott, K., & Elias, M. (2011). Heterogeneity in predator micro-habitat use and the maintenance of Müllerian mimetic diversity. J Theor. Biol., 281, 39–46.

Gotelli, N. J., & Graves, G. R. (1996). Null models in ecology. Smithsonian Institution Press.

Graham, C. H., Parra, J. L., Rahbek, C., & McGuire, J. A. (2009). Phylogenetic structure in tropical hummingbird communities. Proc. Natl. Acad. Sci. USA, 106 (S2), 19673–19678.

Gross, K. (2008). Positive interactions among competitors can produce species-rich communities. Ecol. Lett., 11(9), 929–936.

Hall, J. P. W. (2005). Montane speciation patterns in *Ithomiola* butterflies (Lepidoptera: Riodinidae): Are they consistently moving up in the world? Proc. R. Soc. B., 272(1580), 2457–2466.

Hardy, O. J., & Senterre, B. (2007). Characterizing the phylogenetic structure of communities by an additive partitioning of phylogenetic diversity. J. Ecol., 95(3), 493– 506.

Hawkins, B. A. (2010). Multiregional comparison of the ecological and phylogenetic structure of butterfly species richness gradients. J. Biogeogr., 37(4), 647–656.

Hawkins, B. A., & DeVries, P. J. (2009). Tropical niche conservatism and the species richness gradient of North American butterflies. J. Biogeogr., 36(9), 1698–1711.

Hodkinson, I. D. (2005). Terrestrial insects along elevation gradients: species and community responses to altitude. Biol. Rev. Camb. Philos. Soc., 80(3), 489–513.

Laughlin, D. C., & Abella, S. R. (2007). Abiotic and biotic factors explain independent gradients of plant community composition in ponderosa pine forests. Ecol. Model., 205(1), 231–240.

Lindroth, C. H. (1971). Disappearance as a protective factor. Ent. Scand, 2, 41–48.

Linke, D., Elias, M., Klečková, I., Mappes, J., & Matos-Maravi, P. (2022). Shape of evasive prey can be an important cue that triggers learning in avian predators. Front. Ecol. Evol., 10, 910695.

Loeffler-Henry, K., & Sherratt, T. N. (2024). Selection for evasive mimicry imposed by an arthropod predator. Biol. Lett., 20(1), 20230461.

Mallet, J., & Gilbert, L. E. (2008). Why are there so many mimicry rings? Correlations between habitat, behaviour and mimicry in *Heliconius* butterflies. Biol. J. Linn. Soc., 55, 159–180.

Mallet, J., & Singer, M. (1987). Individual selection, kin selection, and the shifting balance in the evolution of warning colours: the evidence from butterflies. Biol. J. Linn. Soc., 32, 337–350.

Müller, F. (1879). Ituna and Thyridia; a remarkable case of mimicry in butterflies. In: Proc. Entomol. Soc. Lond., p. 20–29.

Myers, N., Mittermeier, R. A., Mittermeier, C. G., da Fonseca, G. A. B., & Kent, J. (2000). Biodiversity hotspots for conservation priorities. Nature, 403(6772), 853–858.

Páez, E., Valkonen, J. K., Willmott, K. R., Matos-Maraví, P., Elias, M., & Mappes, J. (2021). Hard to catch: Experimental evidence supports evasive mimicry. Proc. R. Soc. B., 288 (1946), 20203052

Páez V., E., Kergoat, G. J., Chazot, N., Benmesbah, M., Briscoe, A. D., Finkbeiner, S. D., Freitas, A. V. L., Guralnick, R. P., Hill, R. I., Kronforst, M. R., Magaldi, L. M., Mullen, S. P., Nakamura, I., Owens, H. L., Wahlberg, N., Woodbury, M., Elias, M., & Willmott, K. R. (2026). Phylogeny, systematics and evolution of mimicry patterns in Neotropical limenitidine butterflies. Syst. Entomol., 51(1), e70007.

Paradis, E., & Schliep, K. (2019). ape 5.0: An environment for modern phylogenetics and evolutionary analyses in R. Bioinformatics, 35(3), 526–528.

Pellissier, L., Alvarez, N., Espíndola, A., Pottier, J., Dubuis, A., Pradervand, J.-N., & Guisan, A. (2013). Phylogenetic alpha and beta diversities of butterfly communities correlate with climate in the western Swiss Alps. Ecography, 36(5), 541–550.

Pérochon, E., Rosser, N., Kozak, K., McMillan, W. O., Huertas, B., Mallet, J., Ready, J., Willmott, K., Elias, M., & Doré, M. (2025). Müllerian Mimicry in Neotropical butterflies: one mimicry ring to bring them all and in the jungle bind them. Glob. Ecol. Biogeogr., 34(9), 70127.

Pinheiro, C., & Freitas, A. (2014). Some possible cases of escape mimicry in Neotropical butterflies. Neotrop. Entomol., 43(5), 393–398.

Pinheiro, Freitas, A. V. L., Devries, P., & Penz, C. M. (2016). Both palatable and unpalatable butterflies use bright colors to signal difficulty of capture to predators. Neotrop. Entomol., 45, 107–113.

Ruxton, G. D., Speed, M., & Sherratt, T. N. (2004). Evasive mimicry: when (if ever) could mimicry based on difficulty of capture evolve? Proc. R. Soc. B., 271, 2135–2142.

Someren, V., & Jackson, T. (1959). Some comments on the protective resemblance amongst African Lepidoptera (Rhophalocera). J. Lepidopt. Soc., 13, 3.

Torres, K. (2021). Clarifying patterns in host plant use by Adelpha butterflies (Limenitidinae, Nymphalidae). [Thesis., University of the Pacific]. https://scholarlycommons.pacific.edu/uop_etds/3767

Valdovinos, F. S. (2019). Mutualistic networks: moving closer to a predictive theory. Ecol. Lett., 22, 1517–1534.

Valiente-Banuet, A., & Verdú, M. (2007). Facilitation can increase the phylogenetic diversity of plant communities. Ecol. Lett., 10(11), 1029–1036.

Webb, C. O. (2000). Exploring the phylogenetic structure of ecological communities: An example for rain forest trees. Am. Nat., 156(2), 145–155.

Webb, C. O., Ackerly, D. D., McPeek, M. A., & Donoghue, M. J. (2002). Phylogenies and community ecology. Annu. Rev. Ecol. Evol.Syst. 33, 475–505.

Willmott, K., Hall, J. P. W., & Lamas, G. (2001). Systematics of *Hypanartia* (Lepidoptera: Nymphalidae: Nymphalinae), with a test for geographical speciation mechanisms in the Andes. Syst. Entomol., 26, 369–399.

Willmott, K. R. (2003a). Cladistic analysis of the Neotropical butterfly genus *Adelpha* (Lepidoptera: Nymphalidae), with comments on the subtribal classification of Limenitidini. Syst. Entomol., 28(3), 279–322.

Willmott, K. R. (2003b). The Genus Adelpha: Its Systematics, Biology and Biogeography. Nymphalidae: Limenitidini). Scientific Publishers.

Willmott, K. R., & Mallet, J. (2004). Correlations between adult mimicry and larval host plants in ithomiine butterflies. Proc. R. Soc. B, 271, *S5*, S266–S269.

Willmott, K. R., Willmott, J. C. R., Elias, M., & Jiggins, C. D. (2017). Maintaining mimicry diversity: optimal warning colour patterns differ among microhabitats in Amazonian clearwing butterflies. Proc. R. Soc. B, 284, 20170744.

Wisz, M. S., Pottier, J., Kissling, W. D., Pellissier, L., Lenoir, J., Damgaard, C. F., Dormann, C. F., Forchhammer, M. C., Grytnes, J.-A., Guisan, A., Heikkinen, R. K., Høye, T. T., Kühn, I., Luoto, M., Maiorano, L., Nilsson, M.-C., Normand, S., Öckinger, E., Schmidt, N. M., … Svenning, J.-C. (2013). The role of biotic interactions in shaping distributions and realised assemblages of species: implications for species distribution modelling. Biol. Rev., 88(1), 15–30.

