## Supporting information for "Evasive mimicry and altitude shape the community structure of diverse neotropical limenitidine butterflies"

### Text S1. Phylogenetic analyses to generate the time-calibrated tree of *Adelpha* and *Adelphina* at the subspecies level

To examine the phylogenetic and mimicry structure of communities for the *Adelpha* and *Adelphina* species distributed in Ecuador, we generated a time-calibrated phylogeny at the subspecies level (146 taxa i.e., species and subspecies) using the subspecies-level maximum likelihood (ML) IQTREE (v3) from Páez V et al.’s (2026) study as the guide tree. Divergence times for the comprehensive time-calibrated phylogeny were estimated using uncorrelated lognormal relaxed clocks (Drummond et al. 2006) as implemented in BEAST (Baele et al. 2025). Nine calibration points were enforced using uniform distributions (see the table below). The molecular dataset was partitioned into eight regions based on the result of the *Modelfinder* analysis, the HKY nucleotide substitution model (Hasegawa et al. 1985) was used and the tree model was set to a birth-death speciation process (Gernhard, 2008). The analyses consisted of one Markov chain Monte Carlo (MCMC) run of 50 million generations, sampling parameters and trees every 1000 generations. After discarding the first 25% as burn-in, the maximum clade credibility (MCC) tree was generated using TreeAnnotator v1.10.4, with median node ages and their 95% highest posterior density (HPD) intervals. Convergence was assessed visually and by checking effective sample sizes (ESS), using a recommended threshold of 200 for remevant parameters, in Tracer v1.7.2 (Rambaut et al., 2018).

*List of calibration points enforced for the ultrameric tree generation.*

| calib. point | most recent common ancestor (MRCA) | min age (Ma) | max age (Ma) |
| --- | --- | --- | --- |
| *1* | *Athyma and Adelpha + Adelphina* | *20.7* | 29.42 |
| *2* | *Limenitis clade 1* | 10.54 | 16.73 |
| *3* | *Limenitis clade 2* | 11.2 | 18.32 |
| *4* | *Adelpha* | 12.96 | 18.69 |
| *5* | *Adelphina* | 6.2 | 12.41 |
| *6* | *Moduza and Adelpha + Adelphina* | 22.2 | 31.57 |
| *7* | *Parasarpa and Adelpha + Adelphina* | 18.73 | 26.22 |

| | | | |
|---|---|---|---|
| *8* | *Adelpha clade 1* | 6.66 | 12.59 |
| *9* | *Adelpha clade 2* | 11.3 | 16.69 |

### REFERENCES

- Baele, G., Ji, X., Hassler, G. W., McCrone, J. T., Shao, Y., Zhang, Z., Holbrook, A. J., Lemey, P., Drummond, A. J., Rambaut, A., & Suchard, M. A. (2025). BEAST X for Bayesian phylogenetic, phylogeographic and phylodynamic inference. *Nat. Methods*, *22*(8), 1653–1656.

- Drummond AJ, Ho SYW, Phillips MJ, Rambaut A (2006) Relaxed Phylogenetics and Dating with Confidence. *PLoS Biol. 4*(5): e88.

- Gernhard, T. (2008) The conditioned reconstructed process. *J. Theor. Biol*., *253,* 769–778.

- Hasegawa, M., Kishino, H., & Yano, T. (1985). Dating of the human-ape splitting by a molecular clock of mitochondrial DNA. *J. Mol. Evol., 22*(2), 160–174.

- Páez V., E., Kergoat, G. J., Chazot, N., Benmesbah, M., Briscoe, A. D., Finkbeiner, S. D., Freitas, A. V. L., Guralnick, R. P., Hill, R. I., Kronforst, M. R., Magaldi, L. M., Mullen, S. P., Nakamura, I., Owens, H. L., Wahlberg, N., Woodbury, M., Elias, M., & Willmott, K. R. (2026). Phylogeny, systematics and evolution of mimicry patterns in Neotropical limenitidine butterflies. *Syst. Entomol.*, *51*(1), e70007.

- Rambaut, A., Drummond, A.J., Xie, D., Baele, G. & Suchard, M.A. (2018) Posterior summarisation in Bayesian phylogenetics using tracer 1.7. *Syst. Biol.*, *67*(5), 901–904.

### Text S2. Sampling protocol

The abundance dataset was extracted from the database generated by a butterfly monitoring program led by Keith Willmott from 2005 to 2019 in Ecuador which consisted of different sampling periods using standardised sampling: Van Someren-Rydon traps (Rydon 1964) baited with fruit (banana fermented for 2 days) and/or carrion (rotting shrimp or fish that had been decomposing for 11–20 days). At each sampling point, two bait traps were set up in two different strata, understory (1.5 m) and canopy (20–27 m). Traps were checked daily during 5 to 10 days per session for YAS (Yasuni), CAN (Canandé), ELDD (El Durango), MASH (Mashpi) sites, 15 days for LOSC (Los Cedros), and more or less continuously between one sampling session for ANG (Anangu) (24 days) and ARC (Arco Iris) (52 days). The traps were opened and baited on the first trapping day, and over the next days, traps were checked and all trapped butterflies were collected and placed in glassine envelopes. Traps were baited and checked at least once per day, but depended on weather (e.g., if baited in the morning then rained all day, not checked again, but if sunny all day, probably checked several times). All collected material was examined and identified in the laboratory. All collected specimens were deposited in the Section of Invertebrates, Museo QCAZ of the Pontificia Universidad Católica del Ecuador, the McGuire Center for Lepidoptera, Florida Museum of Natural History, University of Florida, and the INABIO, Ecuador.

| **Sampling effort** | **ANG** | **YS** | **WILS** | **ARC** | **CAN** | **ELDD** | **MASH** | **LOSC** |
|---|---|---|---|---|---|---|---|---|
| *total number of visits (sessions)* | 1 | 38 | 22 | 1 | 18 | 18 | | 2 |
| *mean number of days per session* | 24 | 6 | 5 | 52 | 6 | 5 | | 15 |
| *total number of days* | 24 | 215 | 108 | 52 | 108 | 79 | | 30 |
| *total number of traps* | 32 | 64 | | 16 | 32 | 64 | | 20 |
| *number of visits per day* | 2 | 1 | 1 | 2 | 1 | 2 | | 2 |

List of missing species and subspecies in our study

**Incidence dataset:** *Adelpha capucinus capucinus, Adelpha cytherea olbia, Adelpha erotia erotia, Adelpha iphicleola gortyna, Adelpha. radiata explicator, Adelphina corcyra aretina.*

**Abundance dataset:** *Adelpha argentea, Adelpha capucinus capucinus, Adelpha cytherea olbia, Adelpha erotia erotia, Adelpha erymanthis fortunata, Adelpha iphicleola gortyna, Adelpha irmina tumida, Adelpha nea nea, Adelpha paraena lecromi, Adelpha radiata aiellae, Adelpha radiata explicator, Adelpha saundersii frontina, Adelpha shuara, Adelpha sichaeus, Adelpha thoasa manilia, Adelpha viracocha hewitsoni, Adelphina corcyra aretina, Adelphina corcyra collina.*

*Adelpha levona* is not represented in the phylogeny, thus for the analyses considering the phylogenetic relationships, we excluded this species from the dataset.

### Text S3. Simulation of altitudinal niche considering the effect of phylogeny for the MAD and Phylogenetic Kruskal Wallis & Wilcoxon tests

Prior to simulating trait evolution, we tested for the neutral evolutionary model that best fitted the observed altitudinal niche evolution. We estimated Pagel’s (1999) Lambda ($\lambda$) parameter (*motmot* version 4.0.5 R package), which provides the best fit to our data.

We rescaled our tree according to the best-fitting value of $\lambda$ and simulated the mean altitudinal niche evolution 999 times. Simulated altitudinal niche values under neutral evolution are used for further analyses. We used the R package *geiger* version 4.0.4 for this analysis.

**Figure S1 Time-calibrated phylogeny of *Adelpha* and *Adelphina* at the subspecies level.** Time-calibrated phylogeny at the subspecies level (146 taxa i.e., species and subspecies) generated with BEAST v1.10.5 and using the subspecies-level maximum likelihood tree from Páez et al. (2026) as a guide tree. This tree was used to extract the two reduced trees, with species present in the abundance and incidence dataset, to perform the phylogenetic and mimicry structure analyses.

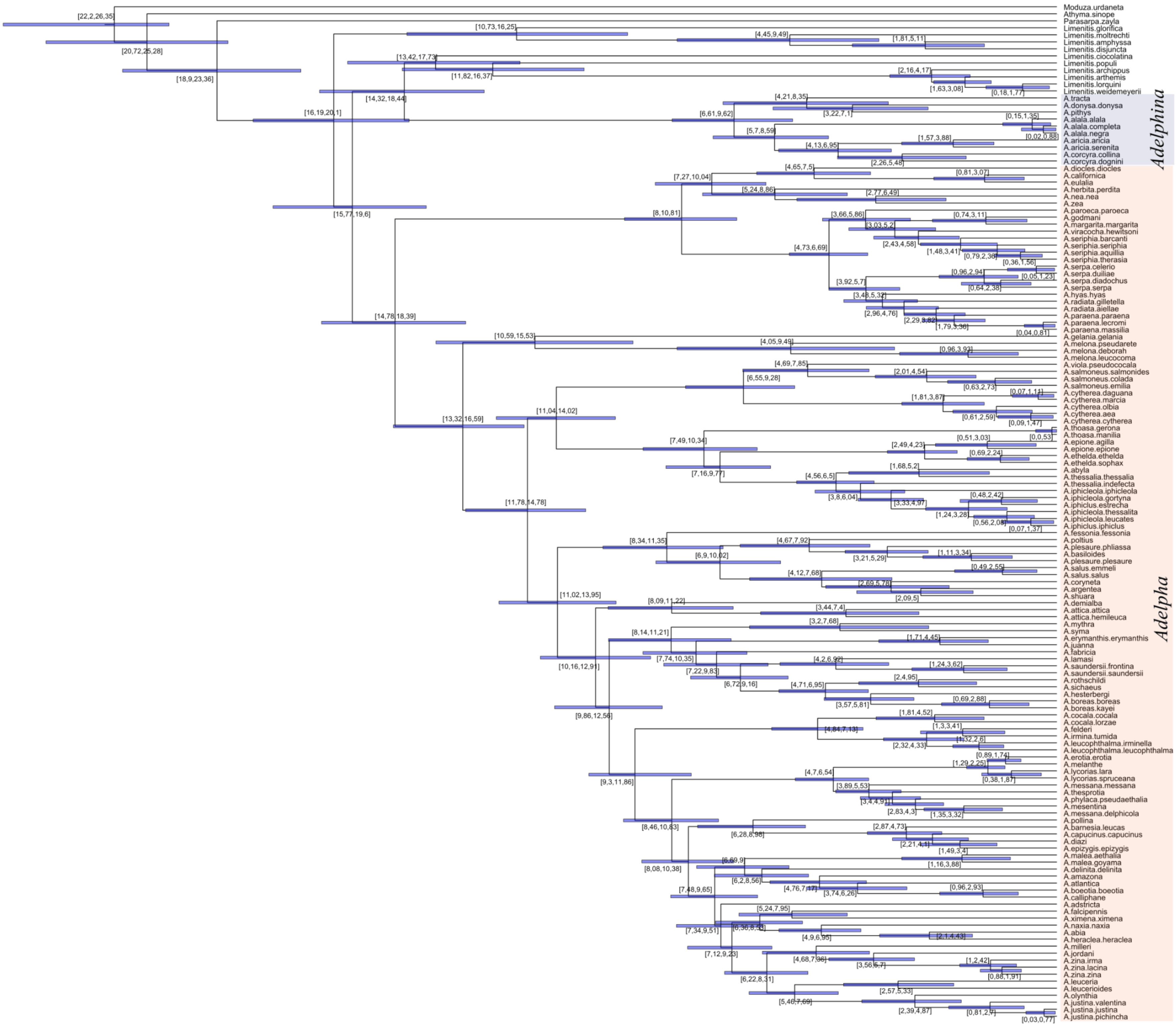

Moduza.urdaneta
Athyma.sinope
Parasarpa.zayla
Limenitis.glorifica
Limenitis.moltrechti
Limenitis.amphyssa
Limenitis.disjuncta
Limenitis.ciocolatina
Limenitis.populi
Limenitis.archippus
Limenitis.arthemis
Limenitis.lorquini
Limenitis.weidemeyerii
Adelphina
A.tracta
A.donysa.donysa
A.pithys
A.alala.alala
A.alala.completa
A.alala.negra
A.aricia.aricia
A.aricia.serenita
A.corcyra.collina
A.corcyra.dognini
Adelpha
A.diocles.diocles
A.californica
A.eulalia
A.herbita.perdita
A.nea.nea
A.zea
A.paroeca.paroeca
A.godmani
A.margarita.margarita
A.viracocha.hewitsoni
A.seriphia.barcanti
A.seriphia.seriphia
A.seriphia.aquillia
A.seriphia.therasia
A.serpa.celerio
A.serpa.duiliae
A.serpa.diadochus
A.serpa.serpa
A.hyas.hyas
A.radiata.gilletella
A.radiata.aiellae
A.paraena.paraena
A.paraena.lecromi
A.paraena.massilia
A.gelania.gelania
A.melona.pseudarete
A.melona.deborah
A.melona.leucocoma
A.viola.pseudococala
A.salmoneus.salmonides
A.salmoneus.colada
A.salmoneus.emilia
A.cytherea.daguana
A.cytherea.marcia
A.cytherea.olbia
A.cytherea.aea
A.cytherea.cytherea
A.thoasa.gerona
A.thoasa.manilia
A.epione.agilla
A.epione.epione
A.ethelda.ethelda
A.ethelda.sophax
A.abyla
A.thessalia.thessalia
A.thessalia.indefecta
A.iphicleola.iphicleola
A.iphicleola.gortyna
A.iphiclus.estrecha
A.iphicleola.thessalita
A.iphicleola.leucates
A.iphiclus.iphiclus
A.fessonia.fessonia
A.poltius
A.plesaure.phliassa
A.basiloides
A.plesaure.plesaure
A.salus.emmeli
A.salus.salus
A.coryneta
A.argentea
A.shuara
A.demialba
A.attica.attica
A.attica.hemileuca
A.mythra
A.syma
A.erymanthis.erymanthis
A.juanna
A.fabricia
A.lamasi
A.saundersii.frontina
A.saundersii.saundersii
A.rothschildi
A.sichaeus
A.hesterbergi
A.boreas.boreas
A.boreas.kayei
A.cocala.cocala
A.cocala.lorzae
A.felderi
A.irmina.tumida
A.leucophthalma.irminella
A.leucophthalma.leucophthalma
A.erotia.erotia
A.melanthe
A.lycorias.lara
A.lycorias.spruceana
A.messana.messana
A.thesprotia
A.phylaca.pseudaethalia
A.mesentina
A.messana.delphicola
A.pollina
A.barnesia.leucas
A.capucinus.capucinus
A.diazi
A.epizygis.epizygis
A.malea.aethalia
A.malea.goyama
A.delinita.delinita
A.amazona
A.atlantica
A.boeotia.boeotia
A.calliphane
A.adstricta
A.falcipennis
A.ximena.ximena
A.naxia.naxia
A.abia
A.heraclea.heraclea
A.milleri
A.jordani
A.zina.irma
A.zina.lacina
A.zina.zina
A.leuceria
A.leucerioides
A.olynthia
A.justina.valentina
A.justina.justina
A.justina.pichincha
[22,2,26,35]
[20,72,25,28]
[18,9,23,36]
[16,19,20,1]
[10,73,16,25]
[4,45,9,49]
[1,81,5,11]
[15,77,19,6]
[14,32,18,44]
[13,42,17,73]
[11,82,16,37]
[2,16,4,17]
[1,63,3,08]
[0,18,1,77]
[6,61,9,62]
[4,21,8,35]
[3,22,7,1]
[5,7,8,59]
[0,15,1,35]
[0,02,0,88]
[4,13,6,95]
[1,57,3,88]
[2,26,5,48]
[14,78,18,39]
[8,10,81]
[7,27,10,04]
[4,65,7,5]
[0,81,3,07]
[5,24,8,86]
[2,77,6,49]
[4,73,6,69]
[3,66,5,86]
[3,03,5,2]
[0,74,3,11]
[2,43,4,58]
[1,48,3,41]
[0,79,2,36]
[0,36,1,56]
[3,92,5,7]
[0,96,2,94]
[0,05,1,23]
[0,64,2,38]
[3,48,5,32]
[2,96,4,76]
[2,29,3,82]
[1,79,3,36]
[0,04,0,81]
[13,32,16,59]
[10,59,15,53]
[4,05,9,49]
[0,96,3,93]
[11,78,14,78]
[11,04,14,02]
[6,55,9,28]
[4,69,7,85]
[2,01,4,54]
[0,63,2,73]
[1,81,3,87]
[0,07,1,11]
[0,61,2,59]
[0,09,1,47]
[7,49,10,34]
[0,0,53]
[7,16,9,77]
[2,49,4,23]
[0,51,3,03]
[0,69,2,24]
[4,56,6,5]
[1,68,5,2]
[3,8,6,04]
[3,33,4,97]
[1,24,3,28]
[0,48,2,42]
[0,56,2,08]
[0,07,1,37]
[11,02,13,95]
[8,34,11,35]
[6,9,10,02]
[4,67,7,92]
[3,21,5,29]
[1,11,3,34]
[4,12,7,68]
[0,49,2,55]
[2,69,5,78]
[2,09,5]
[10,16,12,91]
[8,09,11,22]
[3,44,7,4]
[9,86,12,56]
[8,14,11,21]
[3,2,7,68]
[7,74,10,35]
[1,71,4,45]
[7,22,9,83]
[6,72,9,16]
[4,2,6,92]
[1,24,3,62]
[4,71,6,95]
[2,4,95]
[3,57,5,81]
[0,69,2,88]
[9,3,11,86]
[4,84,7,13]
[1,81,4,52]
[2,32,4,33]
[1,3,3,41]
[1,32,2,6]
[8,46,10,83]
[4,7,6,54]
[1,29,2,25]
[0,89,1,74]
[0,38,1,87]
[3,89,5,53]
[3,4,4,91]
[2,83,4,3]
[1,35,3,32]
[8,08,10,38]
[6,28,8,98]
[2,87,4,73]
[2,21,4,1]
[1,49,3,4]
[7,48,9,65]
[6,69,9]
[1,16,3,88]
[6,2,8,56]
[4,76,7,17]
[3,74,6,26]
[0,96,2,93]
[7,34,9,51]
[7,12,9,23]
[6,36,8,53]
[5,24,7,95]
[4,9,6,95]
[2,1,4,43]
[6,22,8,31]
[4,68,7,36]
[3,56,5,7]
[1,2,42]
[0,88,1,91]
[5,46,7,69]
[2,57,5,33]
[2,39,4,87]
[0,81,2,7]
[0,03,0,77]

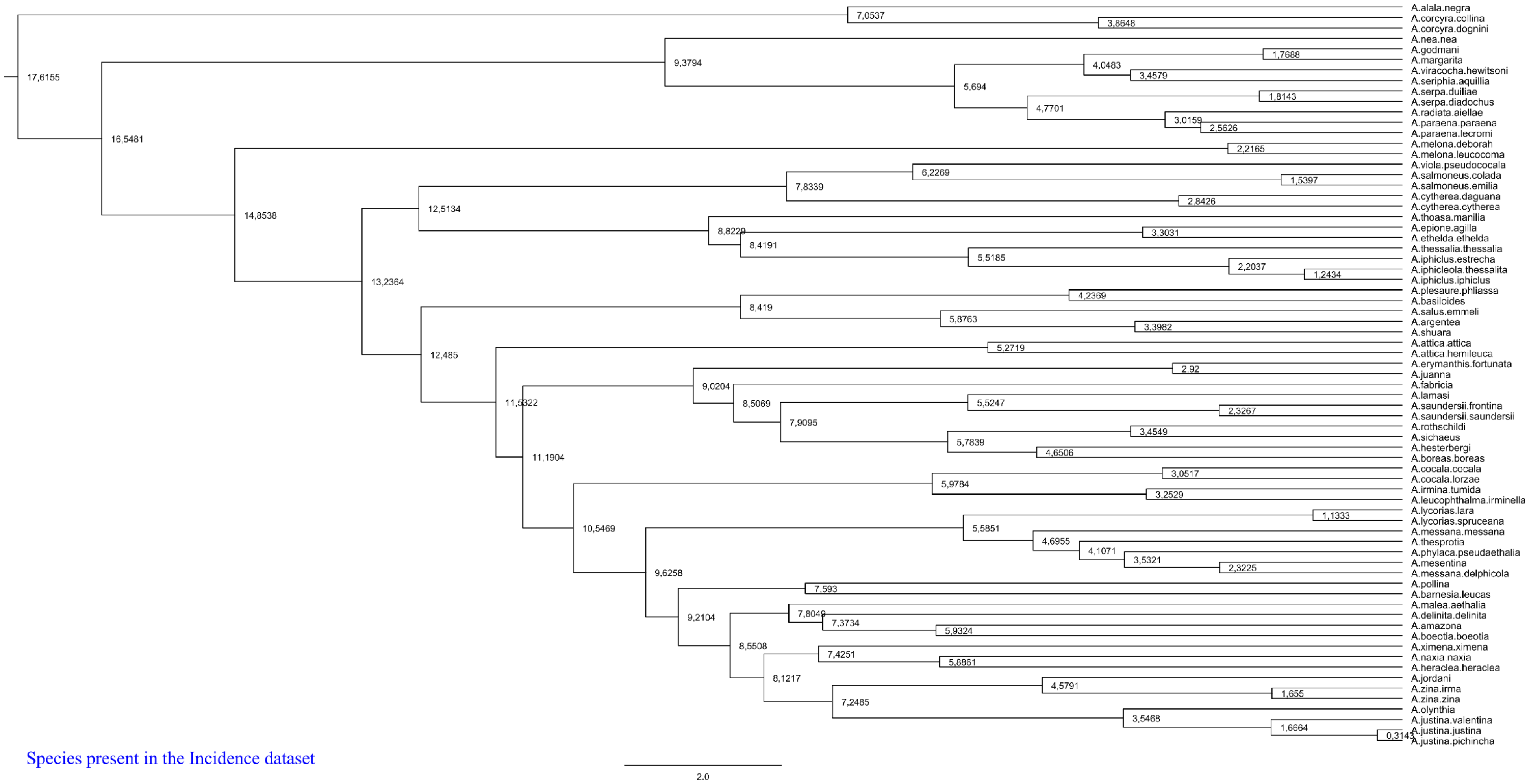

**Figure S2**. Extracted ultrameric trees of *Adelpha* and *Adelphina* for the community structure analyses. These trees only include species occurring in Ecuador and that are present in the incidence datasets to perform the former phylogenetic and mimicry structure analyses.

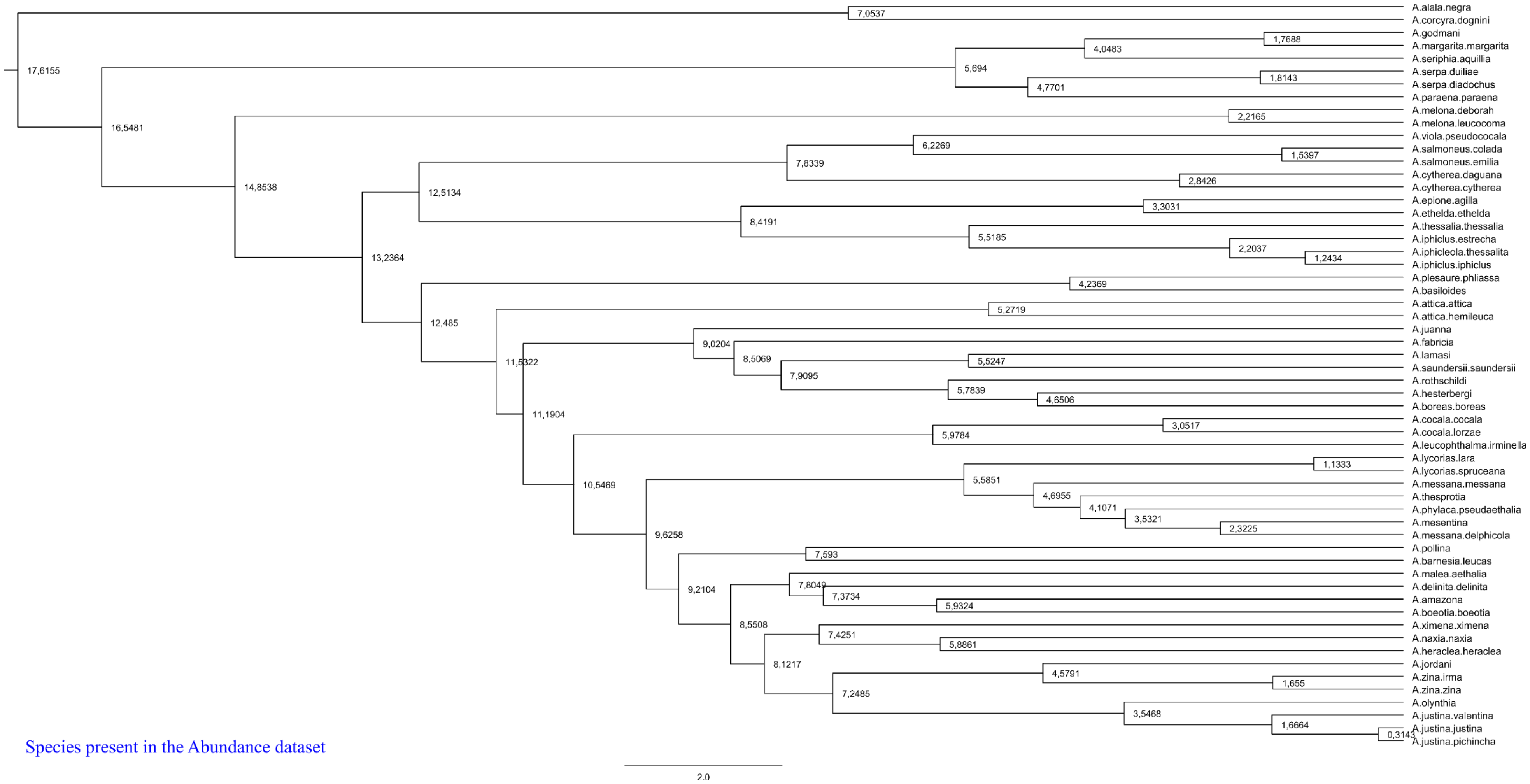

**Figure S3**. Extracted ultrameric trees of *Adelpha* and *Adelphina* for the community structure analyses. These trees only include species occurring in Ecuador and that are present in the abundance datasets to perform the former phylogenetic and mimicry structure analyses.

**Table S1.** Phylogenetic structure and phylogenetic differentiation related to altitude. Results summary from the analyses using the $P_{ST}$ and $\Pi_{ST}$ index.

| **All communities** | | | | | |
|---|---|---|---|---|---|
| | ***Obs*** | ***Ist*** | ***% CI / ρM*** | ***p*** | ***pattern*** |
| ***Abundance data set*** | | | | | |
| Global $P_{ST}$ | 0.190 | 0.227 | CI 5-95%= 0.194; 0.264 | 0.022 | overdisp. |
| Partial Mantel test (pairwise $P_{ST}$ ) | | | $\rho M$= 0.373 | 0.018 | |
| ***Incidence data set*** | ***Obs*** | ***random*** | ***% CI / ρM*** | ***p*** | ***pattern*** |
| Global $\Pi_{ST}$ | -0.009 | 0.000 | CI 5-95%= -0.014; 0.002 | 0.158 | random |
| Partial Mantel test (pairwise $\Pi_{ST}$) | | | $\rho M$= 0.449 | 0.001 | |
| **West vs East communities** | | | | | |
| | ***Obs*** | ***Ist*** | ***% CI / ρM*** | ***p*** | ***pattern*** |
| ***Abundance data set*** | | | | | |
| Global $P_{ST}$ | 0.116 | 0.201 | CI 5-95%= 0.141; 0.273 | 0.01 | overdisp. |
| ***Incidence data set*** | ***Obs*** | ***random*** | ***% CI / ρM*** | ***p*** | ***pattern*** |
| Global $\Pi_{ST}$ | -0.009 | 0.000 | CI 5-95%= -0.006; 0.010 | 0.006 | overdisp. |
| **West community** | | | | | |
| | ***Obs*** | ***random*** | ***% CI / ρM*** | ***p*** | ***pattern*** |
| Global $\Pi_{ST}$ | 0.007 | 0.000 | CI 5-95%= -0.014; 0.015 | 0.197 | random |
| Partial Mantel test (pairwise $\Pi_{ST}$ ) | | | $\rho M$=0.523 | 0.001 | |
| **East community** | | | | | |
| | ***Obs*** | ***random*** | ***% CI / ρM*** | ***p*** | ***pattern*** |
| Global $\Pi_{ST}$ | -0.004 | 0.000 | CI 5-95%= -0.014 ; 0.019 | 0.414 | random |
| Partial Mantel test (pairwise $\Pi_{ST}$ ) | | | $\rho M$=0.597 | 0.001 | |

**Table S2. Pairwise Bray-Curtis distance analyses test for the co-occurrence of co-mimetic species.** Results summary from the Bray-Curtis distance analyses performed on colour patterns with more than 3 taxa.

| **All communities** | | | | |
|---|---|---|---|---|
| ***Abundance dataset*** | ***Obs*** | ***sim*** | ***% CI*** | ***p*** |
| Global Bray-Curtis $P_{ST}$ | 0.849 | 0.907 | CI 5%= 0.890 | 0.001 |

| **Per ring BC** | ***N taxa*** | ***N pairs*** | ***BC Obs*** | ***BC Mean*** | ***BC 2.5*** | ***BC 97.5*** | ***p*** |
|---|---|---|---|---|---|---|---|
| COCALA | 23 | 253 | 0.815 | 0.907 | 0.874 | 0.933 | 0.000 |

| | | | | | | | |
|---|---|---|---|---|---|---|---|
| IPHICLUS | 16 | 120 | 0.909 | 0.907 | 0.855 | 0.943 | 0.499 |
| SALMONEUS | 8 | 28 | 0.927 | 0.905 | 0.803 | 0.967 | 0.670 |
| ***Incidence dataset*** | | ***Obs*** | ***sim*** | ***% CI*** | | ***p*** | |
| Global Bray-Curtis $\Pi_{ST}$ | | 0.801 | 0.826 | CI 5%= 0.807 | | 0.014 | |
| **Per ring BC** | ***N taxa*** | ***N pairs*** | ***BC Obs*** | ***BC Mean*** | ***BC 2.5*** | ***BC 97.5*** | ***p*** |
| COCALA | 28 | 435 | 0.758 | 0.826 | 0.782 | 0.865 | 0.001 |
| IPHICLUS | 21 | 300 | 0.87 | 0.827 | 0.77 | 0.869 | 0.977 |
| SALMONEUS | 11 | 55 | 0.857 | 0.824 | 0.714 | 0.899 | 0.746 |

| **West vs East communities** | | | | | | | |
|---|---|---|---|---|---|---|---|
| ***Abundance dataset*** | | ***Obs*** | ***sim*** | ***% CI*** | | ***p*** | |
| Global Bray-Curtis $P_{ST}$ | | 0.763 | 0.790 | CI 5%= 0.766 | | 0.038 | |
| **Per ring BC** | ***N taxa*** | ***N pairs*** | ***BC Obs*** | ***BC Mean*** | ***BC 2.5*** | ***BC 97.5*** | ***p*** |
| COCALA | 23 | 253 | 0.753 | 0.790 | 0.752 | 0.826 | 0.033 |
| IPHICLUS | 16 | 120 | 0.782 | 0.791 | 0.725 | 0.841 | 0.329 |
| SALMONEUS | 7 | 21 | 0.851 | 0.789 | 0.630 | 0.888 | 0.855 |
| ***Incidence dataset*** | | ***Obs*** | ***sim*** | ***% CI*** | | ***p*** | |
| Global Bray-Curtis $\Pi_{ST}$ | | 0.420 | 0.459 | CI 5%= 0.431 | | 0.021 | |
| **Per ring BC** | ***N taxa*** | ***N pairs*** | ***BC Obs*** | ***BC Mean*** | ***BC 2.5*** | ***BC 97.5*** | ***p*** |
| COCALA | 28 | 378 | 0.370 | 0.458 | 0.398 | 0.500 | 0.012 |
| IPHICLUS | 23 | 253 | 0.482 | 0.460 | 0.377 | 0.507 | 0.793 |
| SALMONEUS | 11 | 55 | 0.515 | 0.463 | 0.326 | 0.545 | 0.883 |

| **West community** | | | | | | | |
|---|---|---|---|---|---|---|---|
| | | ***Obs*** | ***sim*** | ***% CI*** | | ***p*** | |
| Global Bray-Curtis $\Pi_{ST}$ | | 0.701 | 0.695 | CI 5%= 0.653 | | 0.563 | |
| **Per ring BC** | ***N taxa*** | ***N pairs*** | ***BC Obs*** | ***BC Mean*** | ***BC 2.5*** | ***BC 97.5*** | ***p*** |
| COCALA | 13 | 78 | 0.689 | 0.696 | 0.576 | 0.790 | 0.396 |
| IPHICLUS | 12 | 66 | 0.73 | 0.694 | 0.569 | 0.792 | 0.714 |
| SALMONEUS | 6 | 15 | 0.725 | 0.693 | 0.473 | 0.864 | 0.588 |

| East community | | | | |
|---|---|---|---|---|
| | ***Obs*** | ***sim*** | ***% CI*** | ***p*** |
| Global Bray-Curtis $\Pi_{ST}$ | 0.681 | 0.705 | CI 5%= 0.671 | 0.115 |

| Per ring BC | *N taxa* | *N pairs* | *BC Obs* | *BC Mean* | *BC 2.5* | *BC 97.5* | *p* |
|---|---|---|---|---|---|---|---|
| COCALA | 24 | 276 | 0.634 | 0.704 | 0.612 | 0.77 | 0.057 |
| IPHICLUS | 16 | 120 | 0.792 | 0.709 | 0.586 | 0.799 | 0.958 |
| SALMONEUS | 6 | 15 | 0.671 | 0.704 | 0.431 | 0.871 | 0.329 |

**Table S3**. **Partial Mantel test for mimetic differentiation and altitude.** Results summary from the pairwise Mantel test.

| Partial Mantel test (pairwise Ist) Mimicry/altitude | $\rho M$ | $p$ | *dataset* |
|---|---|---|---|
| **All communities** | 0.197 | 0.132 | *abundance* |
| | 0.307 | 0.001 | *incidence* |
| **West slope** | 0.552 | 0.001 | *incidence* |
| **East slope** | 0.075 | 0.112 | *incidence* |

**Table S4. Phylogenetic signal in mimicry patterns (MPD) and altitude (Blomberg’s K [BK]).** Results summary table from the Mean Phylogenetic Distance (MPD) and Blomberg’s K (BK) analyses performed on colour patterns with more than three taxa. MPD and BK values among putative co-mimetic taxa were computed and then compared to a null distribution model representing a scenario with no phylogenetic signal, generated via species random permutations (999 times) on the tips of the phylogeny across colour patterns. The presence of a phylogenetic signal in colour pattern is detected if the observed MPD value is significantly lower than that observed in the null distribution (one-tailed test, $\alpha = 0.05$). In the case of altitude (Blomberg’s K statistics), $K=0$ implies no phylogenetic signal and $K=1$ implies character evolution under a Brownian motion model.

| All communities | | | | | | | |
|---|---|---|---|---|---|---|---|
| ***Abundance dataset*** | ***N taxa*** | ***N pairs*** | ***K / MPD*** | ***Sim K/MPD*** | ***CI / MPD Q5*** | ***CI / MPDQ 95*** | ***p clustering*** |
| **BK for altitude** | | | 0.496 | 0.292 | | 0.419 | 0.012 |

| | | | | | | | | |
|---|---|---|---|---|---|---|---|---|
| **Global MPD** | | | 23.98 | 25.51 | 24.6 | | 0.008 | |
| **per mimicry ring MPD** | ***N taxa*** | ***N pairs*** | ***MPD*** | ***Sim MPD*** | ***CI 5%*** | ***CI 95%*** | ***p clust.*** | ***p overd.*** |
| COCALA | 23 | 253 | 22.494 | 25.529 | 23.599 | 27.270 | 0.007 | 0.993 |
| IPHICLUS | 16 | 120 | 27.783 | 25.483 | 22.942 | 27.806 | 0.947 | 0.053 |
| SALMONEUS | 8 | 28 | 22.630 | 25.470 | 21.816 | 28.887 | 0.112 | 0.888 |
| ***Incidence dataset*** | ***N taxa*** | ***N pairs*** | ***K / MPD*** | ***Sim MPD*** | ***CI MPDQ5*** | ***MPDQ 95*** | ***p clustering*** | |
| **BK for altitude** | | | 0.538 | 0.287 | | 0.395 | 0.001 | |
| **Global MPD** | | | 24.65 | 26.24 | 25.54 | | 0.001 | |
| **per mimicry ring MPD** | ***N taxa*** | ***N pairs*** | ***MPD*** | ***Sim MPD*** | ***CI 5%*** | ***CI 95%*** | ***p clust.*** | ***p overd.*** |
| COCALA | 28 | 378 | 23.576 | 26.264 | 24.793 | 27.591 | 0.005 | 0.995 |
| IPHICLUS | 21 | 210 | 27.353 | 26.271 | 24.341 | 27.969 | 0.832 | 0.168 |
| SALMONEUS | 11 | 55 | 22.530 | 26.179 | 23.043 | 28.810 | 0.026 | 0.974 |
| **EAST** | | | | | | | | |
| ***Incidence dataset*** | ***N taxa*** | ***N pairs*** | ***K / MPD*** | ***Sim MPD*** | ***CI MPDQ5*** | ***MPDQ 95*** | ***p clustering*** | |
| **B K for altitude** | | | 0.589 | 0.483 | | 0.655 | 0.117 | |
| **Global MPD** | | | 24.52 | 26.42 | 25.51 | | 0.003 | |
| **per mimicry ring MPD** | ***N taxa*** | ***N pairs*** | ***MPD*** | ***Sim MPD*** | ***CI 5%*** | ***CI 95%*** | ***p clust.*** | ***p overd.*** |
| COCALA | 22 | 231 | 23.722 | 26.415 | 24.726 | 27.907 | 0.008 | 0.992 |
| IPHICLUS | 12 | 66 | 26.393 | 27.735 | 23.364 | 23.738 | 0.781 | 0.219 |
| SALMONEUS | 6 | 15 | 26.479 | 22.727 | 21.679 | 30.458 | 0.097 | 0.903 |

| **WEST** | | | | | | | | |
|---|---|---|---|---|---|---|---|---|
| ***Incidence dataset*** | ***N taxa*** | ***N pairs*** | ***K / MPD*** | ***Sim MPD*** | ***CI MPDQ5*** | ***MPDQ95*** | ***p clustering*** | |
| **B K for altitude** | | | 0.824 | 0.387 | | 0.634 | 0.006 | |
| **Global MPD** | | | 15.3 | 15.66 | 15.08 | | 0.16 | |
| **per mimicry ring MPD** | ***N taxa*** | ***N pairs*** | ***MPD*** | ***Sim MPD*** | ***CI 5%*** | ***CI 95%*** | ***p clust.*** | ***p overd.*** |
| COCALA | 11 | 55 | 24.637 | 26.484 | 23.272 | 29.080 | 0.147 | 0.853 |
| IPHICLUS | 11 | 55 | 29.222 | 26.515 | 23.567 | 29.055 | 0.963 | 0.037 |
| SALMONEUS | 6 | 15 | 23.168 | 26.604 | 21.653 | 30.742 | 0.122 | 0.878 |

**Table S5. Mean altitudinal Distance (MAD).** Results summary table for the Mean Altitudinal Distance analyses.

| **All communities** | | | | | | | |
|---|---|---|---|---|---|---|---|
| ***Abundance dataset*** | | | ***Obs MAD*** | ***Sim MAD*** | ***p*** | ***5% CI*** | ***95% CI*** |
| **Global MAD** | | | 0.771 | 0.983 | 0.002 | 0.875 | 1.077 |
| **per mimicry ring MAD** | ***N taxa*** | ***N pairs*** | ***Obs MAD*** | ***Sim MAD*** | ***p*** | ***5% CI*** | ***95% CI*** |
| COCALA | 23 | 253 | 0.525 | 0.970 | 0.001 | 0.763 | 1.184 |
| IPHICLUS | 16 | 120 | 1.229 | 1.016 | 0.127 | 0.741 | 1.308 |
| SALMONEUS | 8 | 28 | 1.094 | 0.972 | 0.284 | 0.591 | 1.39 |
| ***Incidence dataset*** | | | ***Obs MAD*** | ***Sim MAD*** | ***p*** | ***5% CI*** | ***95% CI*** |
| **Global MAD** | | | 0.943 | 0.973 | 0.280 | 0.872 | 1.055 |
| **per mimicry ring MAD** | ***N taxa*** | ***N pairs*** | ***Obs MAD*** | ***Sim MAD*** | ***p*** | ***5% CI*** | ***95% CI*** |
| COCALA | 28 | 378 | 0.787 | 0.961 | 0.079 | 0.764 | 1.162 |
| IPHICLUS | 21 | 210 | 1.238 | 1.005 | 0.096 | 0.719 | 1.323 |
| SALMONEUS | 11 | 55 | 0.927 | 0.947 | 0.476 | 0.569 | 1.323 |

| **WEST** | | | | | | | |
|---|---|---|---|---|---|---|---|
| ***Incidence dataset*** | | | ***Obs MAD*** | ***Sim MAD*** | ***p*** | ***5% CI*** | ***95% CI*** |
| **Global MAD** | | | 0.995 | 0.985 | 0.513 | 0.838 | 1.115 |
| **per mimicry ring MAD** | ***N taxa*** | ***N pairs*** | ***Obs MAD*** | ***Sim MAD*** | ***p*** | ***5% CI*** | ***95% CI*** |
| COCALA | 11 | 55 | 0.872 | 0.97 | 0.302 | 0.648 | 1.307 |
| IPHICLUS | 11 | 55 | 1.125 | 1.044 | 0.358 | 0.676 | 1.42 |
| SALMONEUS | 6 | 15 | 1.112 | 0.926 | 0.272 | 0.45 | 1.468 |

| **EAST** | | | | | | | |
|---|---|---|---|---|---|---|---|
| ***Incidence dataset*** | | | ***Obs MAD*** | ***Sim MAD*** | ***p*** | ***5% CI*** | ***95% CI*** |
| **Global MAD** | | | 0.911 | 1.00 | 0.078 | 0.894 | 1.093 |
| **per mimicry ring MAD** | ***N taxa*** | ***N pairs*** | ***Obs MAD*** | ***Sim MAD*** | ***p*** | ***5% CI*** | ***95% CI*** |
| COCALA | 22 | 231 | 0.815 | 1.00 | 0.043 | 0.822 | 1.175 |
| EPIONE | 1 | NA | NA | NA | NA | 0.822 | 1.175 |
| IPHICLUS | 12 | 66 | 1.264 | 1.003 | 0.08 | 0.701 | 1.306 |
| LYCORIAS | 1 | NA | NA | NA | NA | 0.822 | 1.175 |

| | | | | | | | |
|---|---|---|---|---|---|---|---|
| MESENTINA | 1 | NA | NA | NA | NA | 0.822 | 1.175 |
| SALMONEUS | 6 | 15 | 0.845 | 0.981 | 0.375 | 0.500 | 1.508 |
| ZINA | 0 | NA | NA | NA | NA | NA | NA |

**Table S6.** Mimicry associated with altitude considering phylogeny. Phylogenetic Kruskal Wallis & Wilcoxon test. Results summary table from the phylogenetic Kruskal Wallis and Wilcoxon tests for Lambda model.

| **All communities** | | | | | |
|---|---|---|---|---|---|
| ***Abundance dataset*** | ***Obs Chi square/W*** | ***Sim Chi square/W*** | ***p*** | ***5% CI*** | ***95% CI*** |
| **Kruskal Wallis (Global)** | 9.414 | 3.336 | 0.056 | | 9.888 |
| **Wilcoxon (pairwise mimicry ring comparison)** | | | | | |
| COCALA vs IPHICLUS | 117.0 | 184.30 | 0.102 | 98.0 | 272.0 |
| COCALA vs SALMONEUS | 27.50 | 92.2 | 0.003 | 56.0 | 129.0 |
| IPHICLUS vs SALMONEUS | 45.50 | 64.10 | 0.201 | 29.0 | 99.0 |
| ***Incidence dataset*** | ***Obs Chi square/W*** | ***Sim Chi square/W*** | ***p*** | ***5% CI*** | ***95% CI*** |
| **Kruskal Wallis (Global)** | 6.179 | 4.948 | 0.292 | | 14.607 |
| **Wilcoxon (pairwise mimicry ring comparison)** | | | | | |
| COCALA vs IPHICLUS | 294.5 | 296.50 | 0.509 | 149.0 | 447.1 |
| COCALA vs SALMONEUS | 65.0 | 154.20 | 0.005 | 99.0 | 205.0 |
| IPHICLUS vs SALMONEUS | 75.0 | 114.40 | 0.186 | 47.0 | 185.0 |

| **WEST** | | | | | |
|---|---|---|---|---|---|
| ***Incidence dataset*** | ***Obs Chi square/W*** | ***Sim Chi square/W*** | ***p*** | ***5% CI*** | ***95% CI*** |
| **Kruskal Wallis (Global)** | 4.808 | 2.729 | 0.166 | | 7.714 |
| **Wilcoxon (pairwise mimicry ring comparison)** | | | | | |
| COCALA vs IPHICLUS | 65.0 | 61.2 | 0.417 | 31.0 | 92.0 |
| COCALA vs SALMONEUS | 12.0 | 32.9 | 0.016 | 17.0 | 49.0 |
| IPHICLUS vs SALMONEUS | 15.0 | 32.50 | 0.080 | 12.0 | 52.0 |

| **EAST** |
|---|

| ***Incidence dataset*** | ***Obs Chi square/W*** | ***Sim Chi square/W*** | ***p*** | ***5% CI*** | ***95% CI*** |
|---|---|---|---|---|---|
| **Kruskal Wallis (Global)** | 4.297 | 1.939 | 0.103 | | 5.804 |
| **Wilcoxon (pairwise mimicry ring comparison)** | | | | | |
| COCALA vs IPHICLUS | 105.0 | 130.4 | 0.188 | 85.0 | 177.0 |
| COCALA vs SALMONEUS | 28.0 | 66.3 | 0.015 | 38.0 | 94.0 |
| IPHICLUS vs SALMONEUS | 27.0 | 36.5 | 0.174 | 19.0 | 53.0 |
